# MuscleKG: An Integrative Knowledge Graph Framework for Muscle Biology

**DOI:** 10.64898/2026.11.28.769892

**Authors:** Srinivasan Ekambaram, Olivia C. Strasburg, Nikolay V. Dokholyan

## Abstract

Skeletal muscle plays a central role in supporting movement and regulating whole-body metabolism. However, understanding skeletal muscle disease requires connecting molecular perturbations, cellular processes, tissue-level functions, and clinical phenotypes, information that remains fragmented across databases. Knowledge graphs unify these resources through shared identifiers and typed relationships. Here we present MuscleKG, a multiscale knowledge graph that integrates 27 public datasets across seven scales of human biology into 541,306 nodes (18 types) and 5,852,955 directed edges (31 types). We pair this protein-resolved graph with knowledge graph embeddings and a retrieval-augmented generation interface for natural-language querying. In held-out link prediction, RotatE achieves a mean reciprocal rank of 0.21 on a dense 1.5 million-triple subgraph and 0.043 under uniform sampling. Across three local language models, graph retrieval raises molecular accuracy from 55.0–62.5% to 93.5–95.5% under blind retrieval and to 99.0–100% under identifier-grounded retrieval, without improving clinical question accuracy. Overall, MuscleKG provides a provenance-tracked resource and a hypothesis-generating framework to prioritize mechanistic studies in skeletal muscle biology.

## Introduction

Skeletal muscle drives locomotion, metabolic homeostasis, and inter-organ signaling. By secreting myokines, muscle tissue also functions as an endocrine organ, coordinating local and systemic physiological responses^1^. Skeletal muscle disorders, including muscular dystrophies, metabolic myopathies, and sarcopenia, disrupt these processes at the molecular, cellular, and tissue levels^23^ (Figure 1). These conditions affect millions of individuals worldwide, yet most still lack effective therapies^4^. Clarifying how molecular changes propagate across scales remains central to explaining muscle dysfunction and prioritizing therapeutic targets.

**Figure 1.**
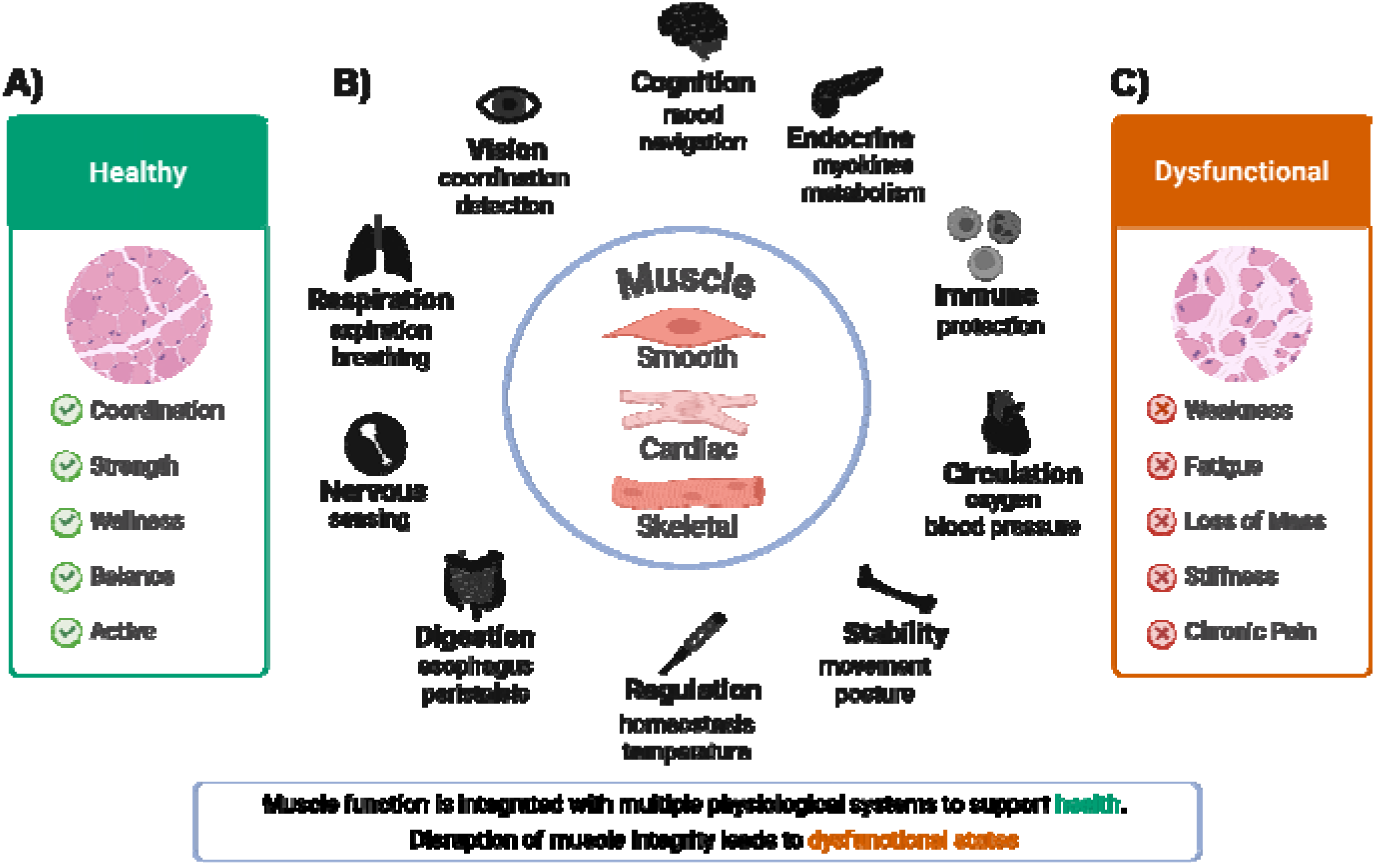
Multiscale physiological roles of skeletal muscle in health and disease. (A) Healthy skeletal muscle architecture, illustrated with a histological myofiber cross-section, supports coordination, strength, balance, and metabolic wellness. (B) Systemic integration of smooth, cardiac, and skeletal muscle with respiration, nervous sensing, digestion, thermoregulation, stability, circulation, immune defense, endocrine myokine signaling, cognition, and vision. (C) Loss of muscle integrity in disease disrupts cross-scale signaling, leading to weakness, fatigue, loss of muscle mass, stiffness, and chronic pain.

Normal muscle physiology relies on tightly coupled regulation across biological scales^5^. The DEAF1–mTORC1 axis exemplifies how transcriptional changes alter protein turnover and downstream muscle performance. In experimental models of muscle aging, elevated DEAF1 expression increases mTOR transcription and mTORC1 signaling, thereby impairing autophagy and driving protein accumulation alongside functional decline^6^. However, mTORC1 also promotes protein synthesis and muscle growth, so its net effect depends on the physiological context and the duration of activation^78^. Capturing this context-dependent biology requires a representation that links transcriptional regulation, protein complexes, cellular processes, and clinical outcomes. Public databases do not yet encode recently characterized axes, such as DEAF1–mTORC1, as curated edges, underscoring the need for a modular graph framework that connects established multiscale muscle disease pathways, such as dystrophin, lamin A/C, and ryanodine receptor 1, while supporting structured ingestion of emerging mechanisms^9,10^.

Data relevant to skeletal muscle biology are distributed across separate genomic, transcriptomic, proteomic, and clinical repositories^11,12,13,14^ (Figure 2A, 2B). Combining these resources for muscle biology is a bottleneck because distinct databases use different biological entities and semantic conventions, and muscle-specific information is embedded within broader biomedical resources. An effective integration framework must reconcile entity identifiers, standardize relationship semantics, and preserve the biological context and provenance of every assertion^15,16^.

**Figure 2.**
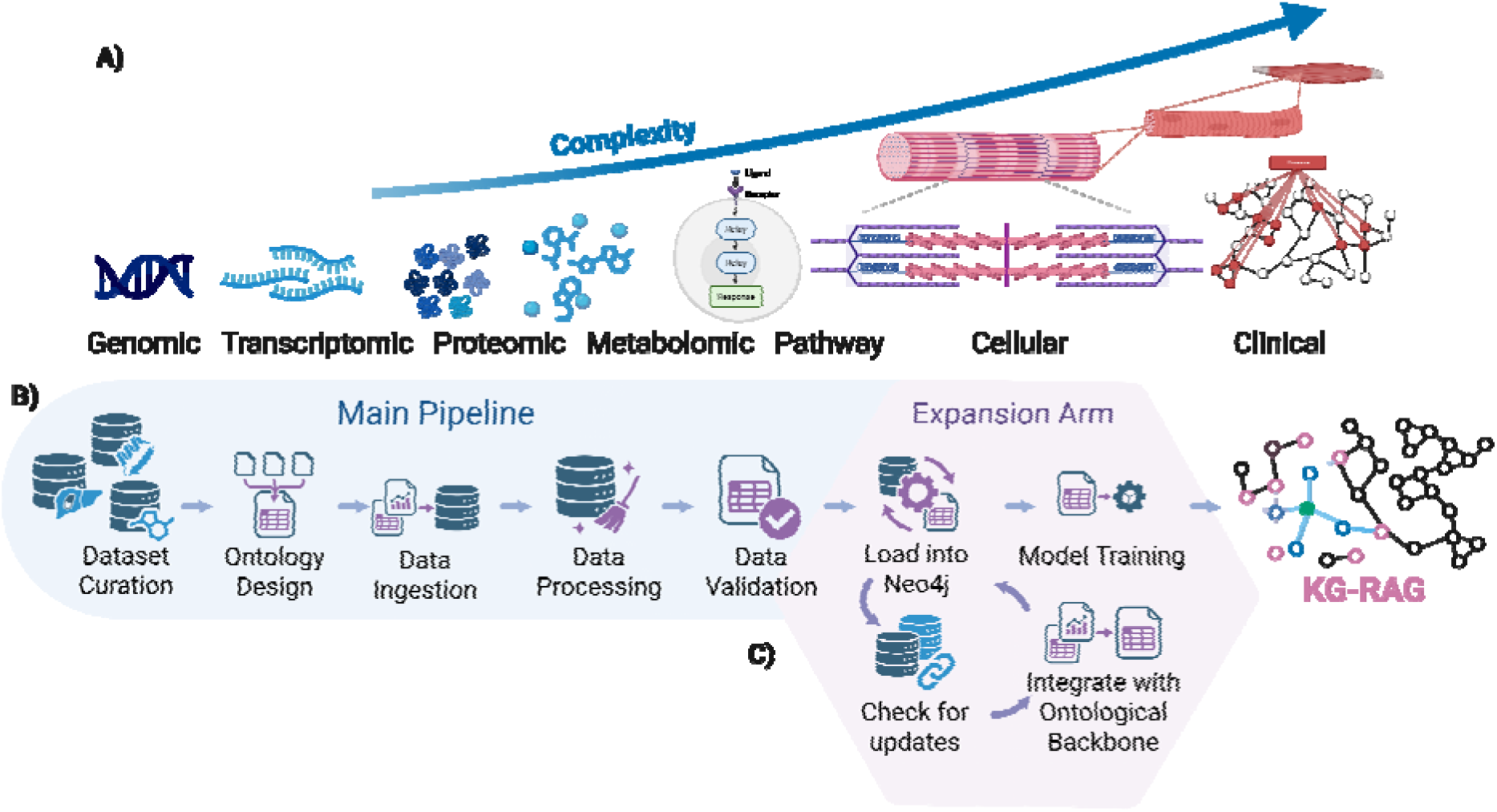
Multiscale biological architecture and modular construction of MuscleKG. (A) Organization of MuscleKG across seven scales of increasing biological complexity from genomic, transcriptomic, proteomic, and metabolomic layers to signaling pathways, cellular structures, and clinical phenotypes spanning 18 entity types and 31 relationship types. (B) Core construction pipeline covering dataset curation, ontology design, data ingestion, processing, validation, Neo4j graph loading, and knowledge graph retrieval-augmented generation (KG-RAG). (C) Modular expansion workflow enabling incremental dataset updates, ontology alignment, and provenance-tracked re-ingestion.

Knowledge graphs unify heterogeneous biological data as typed entities linked by defined relationships^17^. In this representation, nodes represent genes, proteins, biological processes, diseases, and drugs, while directed edges capture specific interactions or associations among them^18^. This structure enables researchers to traverse datasets and organizational scales in a single query. Existing biomedical graphs illustrate complementary applications: GenomicKB^19^ aggregates human genomic datasets and functional annotations, whereas DrugMechDB^20^ encodes curated drug mechanisms as paths that connect therapeutic compounds to downstream biological effects and clinical indications.

At a broader biomedical scale, PrimeKG^21^ combines 20 resources to link 17,080 diseases through 4,050,249 relationships, and OptimusKG^22^ organizes biomedical knowledge across molecular, anatomical, clinical, and environmental domains. Other resources target specialized tasks, such as OREGANO^23^ for drug repurposing and iKraph^24^ for combining large-scale literature extraction with curated databases and genomic analyses. Complementing these graphs, a human skeletal muscle atlas maps cellular diversity across muscle development^25^. MuscleKG serves a distinct objective by integrating muscle-relevant molecular entities, cellular contexts, pathways, and clinical phenotypes into a unified graph that attaches edge-level source annotations across scales.

We present MuscleKG, a multiscale knowledge graph of human skeletal muscle biology that integrates 27 public datasets across seven biological scales and comprises 541,306 nodes (18 entity types) and 5,852,955 directed edges (31 relationship types; Figure 2A). Within this schema, MuscleKG connects curated genes, proteins, post-translational modification (PTM) sites, protein complexes, cell types, pathways, diseases, and drugs through typed, provenance-tracked relationships. We pair the graph with embedding-based link prediction and a knowledge graph retrieval-augmented generation (KG-RAG) interface for natural-language querying. We then evaluate identifier harmonization, held-out link prediction, entity linking, and KG-RAG performance across clinical, molecular, and external benchmarks.

## Results

### Multiscale architecture of MuscleKG

MuscleKG integrates 27 curated datasets into a single graph with 541,306 nodes across 18 entity types and 5,852,955 directed edges across 31 relationship types (Tables 1 and 2; Supplementary Table 1). These entities and relationships span seven scales of human biology: genomic, transcriptomic (via gene-to-tissue and cell-type expression edges), proteomic, metabolomic, pathway, cellular, and clinical (Figure 2A). Post-translational modification (PTM) sites form the largest entity class (248,970 nodes), followed by genes (62,907) and diseases (62,115). Three relationship types (interacts_with, associated_with_disease, and expressed_in) account for 3,193,401 edges, or 54.6% of the full graph (Table 2; Supplementary Figures 1A and 1B).

**Table 1:** Number of nodes in the graph by node type. PTM, post-translational modification; GOTerm, Gene Ontology term.

| **Scale** | **Node type** | **Nodes** |
|---|---|---|
| Genomic | Gene | 62,907 |
| Proteomic | Protein | 25,985 |
| Proteomic | PTM | 248,970 |
| Proteomic | Complex | 5,473 |
| Metabolomic | Compound | 50,795 |
| Metabolomic | Drug | 3,614 |
| Metabolomic | Entity | 2,205 |
| Pathway | Pathway | 2,802 |
| Pathway | GOTerm | 38,738 |
| Cellular | CellType | 222 |
| Cellular | SubcellularLocation | 49 |
| Cellular | SecretomeLocation | 10 |
| Cellular | Tissue | 672 |
| Cellular | Dataset | 5,335 |
| Clinical | Disease | 62,115 |
| Clinical | Phenotype | 19,425 |
| Clinical | SideEffect | 6,060 |
| Clinical | Trait | 5,929 |
|  | Total | 541,306 |

**Table 2:**
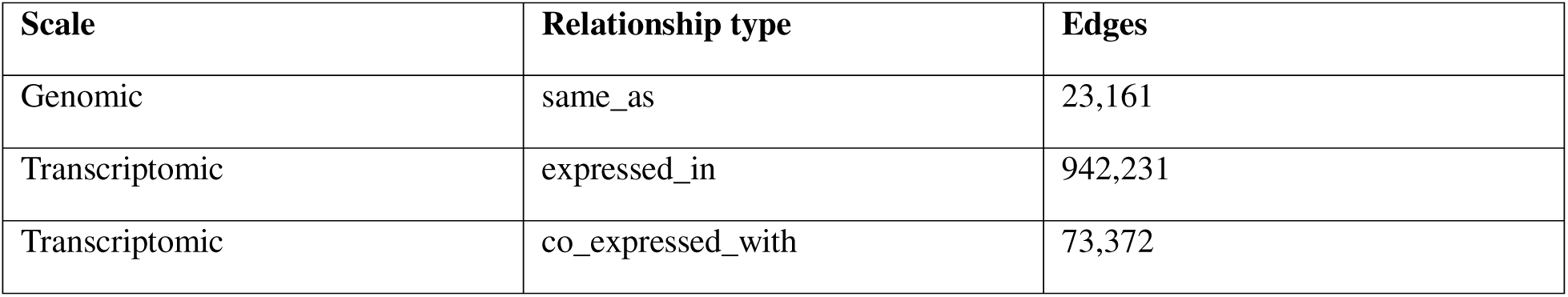
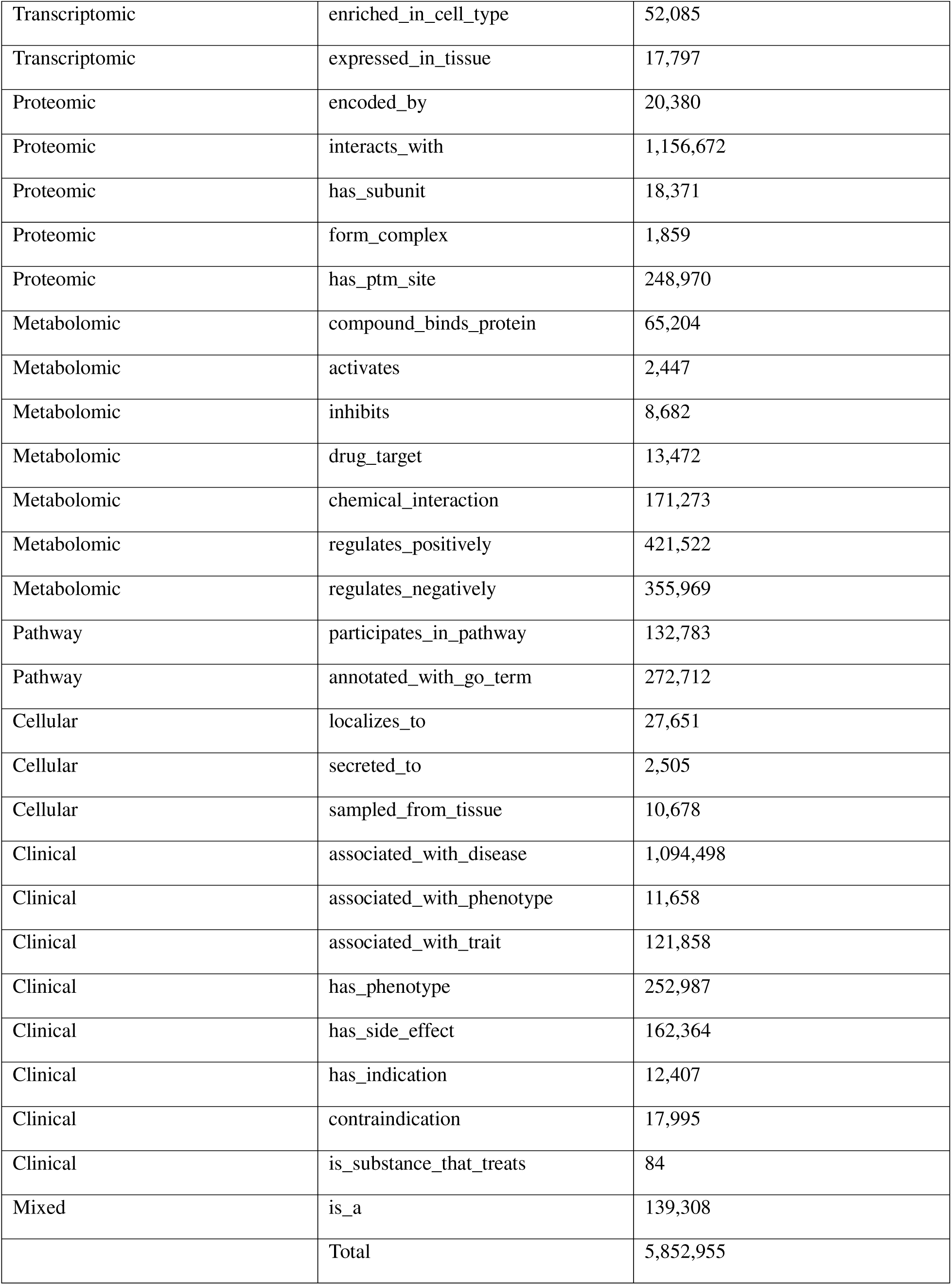
Relationship types in MuscleKG. Each directed triple represents a directed edge in the graph. Some node types appear only at the source or only at the tail of a triple. The Mixed scale denotes cross-scale ontology hierarchy edges (is_a).

After ingestion, we audited every entity type for duplicate records and cross-ontology equivalences. MuscleKG retains equivalent records from distinct ontologies as separate nodes connected by same_as edges, linking 44,941 nodes into 21,780 equivalence groups via 23,161 same_as edges (518,145 conceptual entities across 541,306 nodes). However, residual identity fragmentation remains: 8,949 exact lowercase duplicates of Disease names span 18,535 Disease nodes, and 20,294 Gene nodes carry a ‘Gene’ prefix, separating disease associations from expression nodes.

We also audited every node for a human-readable label. Integrating OREGANO into the main build revealed that 601 Drug nodes used raw Side Effect Resource (SIDER) identifiers instead of drug names (Figure 3). In our curation step, we assign readable names from SIDER, DrugCentral, and OREGANO and record each label’s origin in the name_source property.

**Figure 3.**
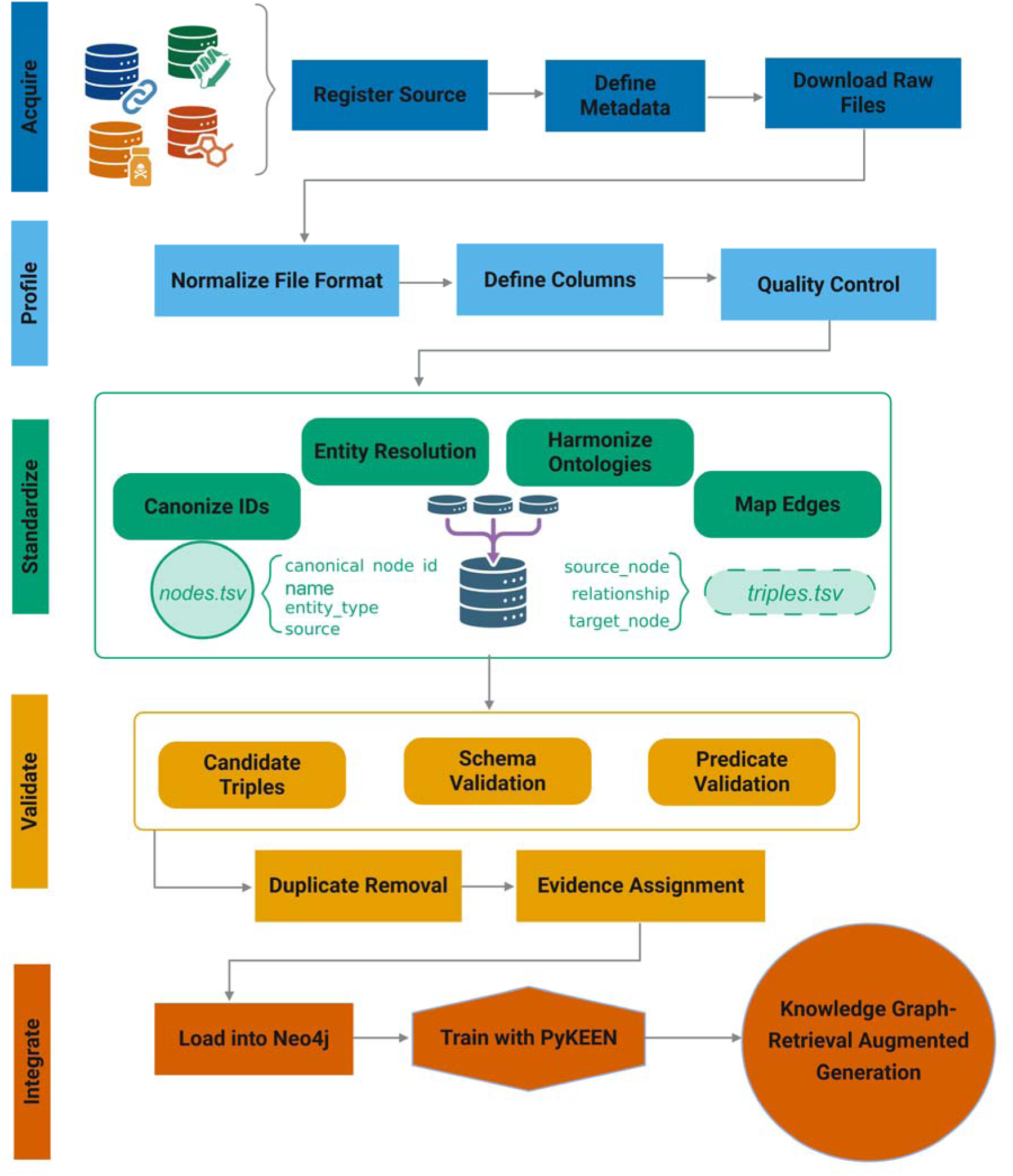
Standardized five-stage data curation and ontology harmonization workflow. Each source dataset advances through Acquire (source registration, metadata definition, and raw file download), Profile (format normalization, column definition, and quality control), Standardize (identifier canonicalization, entity resolution, OBO Foundry ontology harmonization, label curation, and mapping into node and edge tables), Validate (candidate triple generation, Enum schema and predicate validation, deduplication, and evidence assignment with batch provenance), and Integrate (Neo4j import, PyKEEN embedding training, and KG-RAG querying).

### Provenance tracking and quality control

Every edge in MuscleKG records its originating database and, when corroborated across resources, tracks contributing sources and, when provided by the source file, upstream release versions (Supplementary Table 8; Supplementary Data 1). The pipeline logs post-build drug and equivalence additions (34,392 edges) and curated source corrections in dedicated provenance fields to maintain an auditable record (Supplementary Table 8).

Automated topological and quality-control checks confirm structural integrity across the full release. All 5,818,563 main-build edges satisfy endpoint referential integrity, with no missing endpoints across all 541,306 nodes. Post-filtering connectivity checks confirm that 541,304 of 541,306 nodes (99.9%) in the strict_connected release belong to a single giant component, plus one isolated 2-node pair. Across 11 literature-curated relationship types, 2.82 million edges carry explicit PubMed identifiers (pmid_count), including 100% of Comprehensive Resource of Mammalian Protein Complexes (CORUM) has_subunit, SIGNOR form_complex, chemical_interaction, regulates_positively, regulates_negatively, and associated_with_trait edges, along with 94.7% of interacts_with edges. To assess external biological validity following OptimusKG’s literature check, we queried NCBI PubMed title and abstract co-occurrence for a stratified sample of 160 true MuscleKG edges (40 each from associated_with_disease, drug_target, has_phenotype, and interacts_with) alongside 80 type-matched negative-control pairs absent from the graph. Independent PubMed co-occurrence supports 43.8% of true edges (70/160; 21.9% with >6 papers; 62.5% for has_phenotype, 55.0% for interacts_with, 30.0% for drug_target, and 27.5% for associated_with_disease), whereas 95.0% of negative-control pairs (76/80) have zero PubMed support (two-sided Fisher’s exact test, p = 4.35 × 10 ¹¹; Supplementary Figure 2A; Supplementary Data 5a). Consistent with OptimusKG, true edges without exact title/abstract co-mention mainly reflect high-throughput functional genomics, genome-wide association studies (GWAS), or polypharmacology records, and ontology synonyms not yet summarized in the narrative text.

### Identifier harmonization across reference namespaces

We assessed identifier harmonization by mapping each entity type to a designated reference namespace (Supplementary Table 2). For the seven entity types anchored to Open Biological and Biomedical Ontology (OBO) Foundry vocabularies, Chemical Entities of Biological Interest (ChEBI), Gene Ontology (GO), Cell Ontology (CL), Uberon, Mondo, Human Phenotype Ontology (HPO), and Ontology of Biological Attributes (OBA) serve as reference namespaces. The remaining entity types map to primary database namespaces, including UniProt for proteins and Reactome for pathways.

Direct identifier resolution maps 451,254 of 541,306 nodes (83.4%) to their designated namespaces, and traversing same_as links raises overall coverage to 87.6%. Restricting this audit to the seven OBO Foundry entity types yields 71.2% direct mapping and 73.4% coverage after following same_as edges. Excluding PTM sites (248,970 nodes mapped trivially to native PTM sources), direct resolution covers 69.2% of the remaining 292,336 nodes (202,284 nodes), rising to 77.1% after traversing same_as links.

Unresolved nodes retain their native source identifiers rather than being dropped from the graph. These entries primarily comprise gene symbols lacking Ensembl identifiers, tissue and cell-type labels from the Human Protein Atlas (HPA), and Medical Subject Headings (MeSH) compound identifiers.

### Comparison with existing biomedical knowledge graphs

We compared MuscleKG’s scale and schema against six published biomedical knowledge graphs using the counts reported in their respective studies (Table 3). MuscleKG integrates 27 datasets, resulting in 541,306 nodes and 5,852,955 directed edges. By comparison, PrimeKG combines 20 resources into 129,375 nodes across 10 entity types and 4,050,249 relationships; OREGANO contains 88,937 nodes and 824,231 links and DrugMechDB encodes drug mechanisms across 32,588 nodes and 32,249 edges. At a larger scale, GenomicKB reports 347 million entities and 1.36 billion relations, while OptimusKG contains 190,939 nodes across ten entity types and 21,818,752 edges across 27 relationship types. In addition, SPOKE^26^ integrates 41 databases into over 27 million nodes and 53 million edges across 21 entity types (including separate gene and protein nodes) and 55 relationship types.

**Table 3:** MuscleKG and published knowledge graphs. We take the numbers from the other graphs’ publications. PrimeKG reports undirected edges, and MuscleKG reports directed edges. NR, not reported in source publication; * primary sources.

| Knowledge graph | Focus | Sources | Nodes | Edges | Node types | Edge types |
|---|---|---|---|---|---|---|
| MuscleKG (this work) | Skeletal muscle biology | 27 | 541,306 | 5,852,955 | 18 | 31 |
| PrimeKG | Disease and precision medicine | 20 | 129,375 | 4,050,249 | 10 | 30 |
| OREGANO | Drug repurposing | NR | 88,937 | 824,231 | NR | NR |
| DrugMechDB | Drug mechanisms | NR | 32,588 | 32,249 | 14 | 71 |
| GenomicKB | Human genome | over 30 | 347 million | 1.36 billion | NR | NR |
| OptimusKG | General biomedicine | 13* | 190,939 | 21,818,752 | 10 | 27 |
| SPOKE | General precision medicine | 41 | >27 million | >53 million | 21 | 55 |

Of these seven graphs, MuscleKG focuses on skeletal muscle biology and introduces molecular and cellular entity classes not present in PrimeKG’s 10-type schema, such as post-translational modification sites and cell types. These differences reflect representational focus rather than sheer size.

### Muscle subgraph

Matching node labels against a curated term list spanning skeletal, cardiac, and smooth muscle quantifies the named muscle content in MuscleKG. This screen identifies 3,007 muscle-named nodes: 1,573 diseases, 758 GO terms, 522 phenotypes, 65 side effects, 62 tissues, and 27 cell types. Collectively, these nodes participate in 121,191 edges, corresponding to 2.1% of the 5,818,563 edges in the main build.

Through these incident edges, 9,151 Gene nodes (14.5% of all 62,907 Gene nodes) and 5,577 Protein nodes connect directly to muscle-named entities. Specifically, the graph captures muscle tissue expression for 8,151 genes and links 1,112 gene or protein entities to 1,068 muscle diseases. The remainder of the graph supplies the broader human biological network surrounding this muscle core.

### Comparison of muscle coverage with OptimusKG

We applied the same muscle term list to OptimusKG, which returned 2,791 muscle-named nodes, compared with 3,007 in MuscleKG. However, OptimusKG contains 990,489 edges connected to those nodes (4.5% of its graph), compared with 121,191 in MuscleKG. OptimusKG also records muscle tissue expression for 53,814 genes and muscle disease associations for 13,402 genes, compared with 8,151 genes and 1,112 gene or protein entities in MuscleKG.

Accordingly, MuscleKG does not claim to cover a broader overall muscle edge volume than general-purpose graphs. Instead, its strength lies in finer molecular and cellular resolution: 248,970 post-translational modification sites, 5,473 protein complexes, 222 cell types (27 of which are named muscle), and 1,156,672 edges representing protein interactions.

### Protein-level and post-translational modification coverage

Combining 372 proteins enriched in skeletal myocytes with 895 proteins encoded by muscle-disease genes yields 1,213 unique muscle proteins after removing overlap. In MuscleKG, 900 of these proteins have 19,678 post-translational modification sites, including 364 on titin, 131 on lamin A/C, 56 on dystrophin, 29 on desmin, and 21 on dysferlin. Additionally, 1,375 of the 5,473 protein complexes in the graph include at least one muscle protein, and muscle proteins participate in 188,107 protein-interaction edges, of which 11,049 link two muscle proteins.

Separating proteins from genes enables users to query site-level modifications, complex membership, and physical interactions within the same graph. Four flagship muscle disease proteins illustrate this integration (Table 4): (i) dystrophin (DMD, UniProt: P11532) links to 56 PhosphoSitePlus PTM sites (e.g., S1012, S1442, S2037), 123 protein–protein interaction (PPI) partners, 5 pathways, 2 muscle and myoepithelial cell types, 232 disease associations, and 4 FDA-approved exon-skipping antisense drugs in DrugCentral (eteplirsen, golodirsen, viltolarsen, and casimersen); (ii) lamin A/C (LMNA, UniProt: P02545) links to 131 PTM sites (e.g., hotspot K470), 4 CORUM protein complexes (e.g., Emerin and NF-YA–Lamin A complexes), nuclear speckle localization in HPA, 1,366 PPI partners, 9 pathways, 2 cell types, and 259 disease associations; (iii) ryanodine receptor 1 (RYR1, UniProt: P21817; malignant hyperthermia and central core myopathy) links to 19 PTM sites, 64 PPI partners, 6 pathways, 3 HPA subcellular compartments (cytosol, Golgi apparatus, vesicles), 2 cell types, 206 disease associations, and 3 DrugCentral compounds, including dantrolene, procaine, and chlorpromazine; and (iv) titin (TTN, UniProt: Q8WZ42) links to 364 PTM sites, 1 CORUM complex, 358 PPI partners, 6 pathways, 3 cell types, and 351 disease associations. Notably, all 248,970 PTM nodes currently enter as degree-1 leaf annotations (23.3% PMID-backed, without kinase–substrate links), and these four examples also highlight upstream database limits: HPA subcellular calls for RYR1 and LMNA reflect immortalized cell-line staining rather than mature sarcoplasmic reticulum or nuclear lamina; CORUM omits the dystrophin–glycoprotein complex; and DrugCentral links DMD exon-skipping antisense oligonucleotides to the protein node, although they act on DMD pre-mRNA.

**Table 4:**
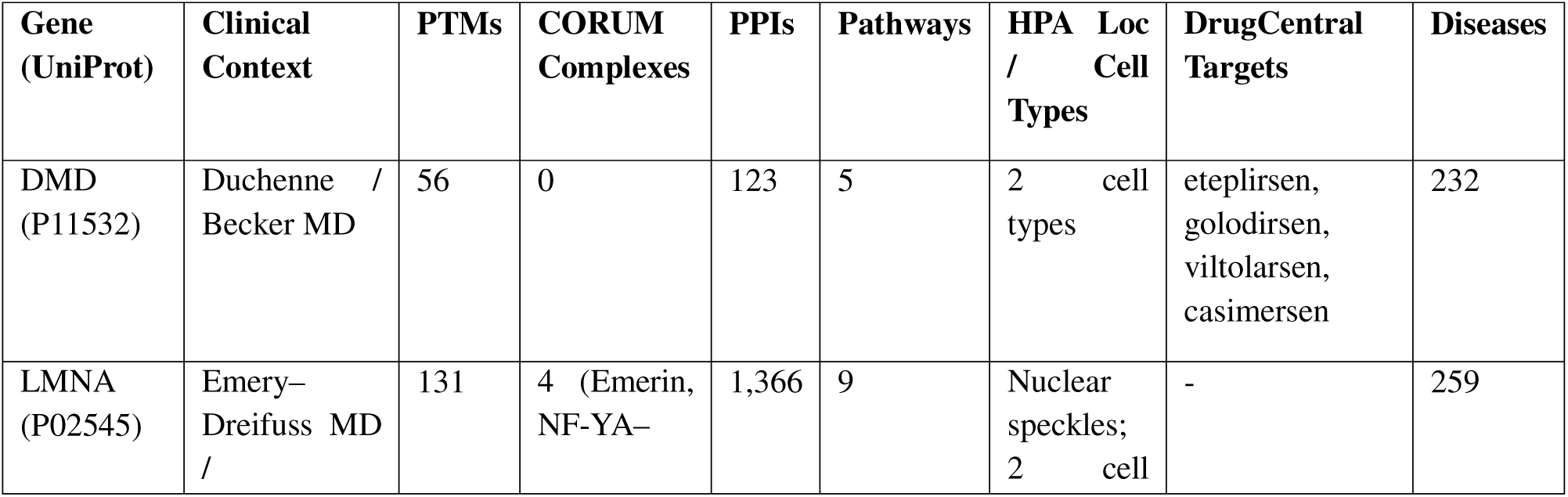
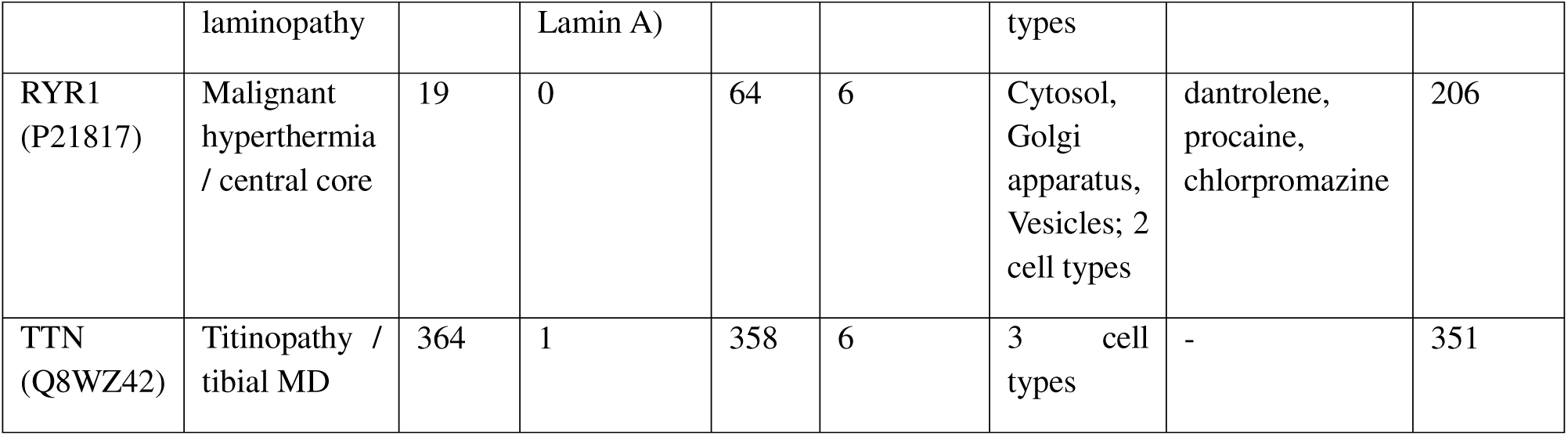
Multiscale representation of four flagship skeletal muscle disease proteins in MuscleKG, spanning post-translational modification sites (PhosphoSitePlus), curated protein complexes (CORUM), protein–protein interactions, pathways, subcellular and cell-type localization (HPA), DrugCentral drug targets, and disease associations. MD, muscular dystrophy; PTM, post-translational modification; PPI, protein–protein interaction; HPA, Human Protein Atlas; Loc, subcellular localization. HPA localizations reflect immortalized cell-line staining (not mature sarcoplasmic reticulum or nuclear lamina), and DrugCentral links DMD exon-skipping antisense drugs to the protein node although they act on DMD pre-mRNA.

### Link prediction with knowledge graph embeddings

To test whether graph embeddings recover missing relationships, we reserved 10% of the 1.5 million sampled triples, spanning 148,244 of 541,306 graph nodes, as a test set and trained the embedding models on the remaining edges. Under this protocol, RotatE achieves a mean reciprocal rank (MRR) of 0.21 and ranks the true target entity first in 13% of test queries (Hits@1 = 0.13). Across broader cutoffs, RotatE places the correct entity within the top three, five, and ten predictions for 23%, 28%, and 36% of queries, respectively (Table 5; Figure 5A).

**Table 5:** Link prediction scores trained on six configurations of four embedding models with PyKEEN on the subgraph of 1.5 million triples. The nsxComplEx configuration uses the pykeen-nsx negative sampler, while the other five use PyKEEN’s basic sampler (hyperparameters in Supplementary Table 6). MRR, mean reciprocal rank; Hits@N, fraction of held-out triples whose true entity ranks within the top N predictions. RotatE scores highest across all metrics, and we use it in the KG-RAG. Under uniform random stratified sampling of 1.5 million triples (194,006 sparser entities), absolute metrics decrease (ComplEx (α = 0.5) MRR = 0.048, RotatE MRR = 0.043 / Hits@10 = 0.088, TransE MRR = 0.034, DistMult MRR = 0.019) while remaining >100-fold above random expectation.

| **Model** | **Setup** | **MRR** | **Hits@1** | **Hits@3** | **Hits@5** | **Hits@10** |
|---|---|---|---|---|---|---|
| RotatE | linearRotatE | 0.206 | 0.130 | 0.226 | 0.281 | 0.363 |
| TransE | linearTransE | 0.147 | 0.076 | 0.158 | 0.210 | 0.293 |
| ComplEx | complex_alpha1_pipeline | 0.136 | 0.078 | 0.143 | 0.185 | 0.251 |
| nsxComplEx | nsxComplEx | 0.130 | 0.077 | 0.137 | 0.174 | 0.234 |
| ComplExBCE | linearComplExBCE | 0.121 | 0.068 | 0.127 | 0.164 | 0.228 |
| DistMult | distmult_alpha1_pipeline | 0.108 | 0.056 | 0.112 | 0.149 | 0.212 |

By comparison, random ranking across the 148,244 entities in the training subgraph yields an expected MRR on the order of 10□□. The substantially higher MRR of RotatE indicates that the training subgraph contains learnable relational structure that supports recovering held-out links. On the storage-order subgraph, RotatE scores highest across all reported metrics (Table 5; Supplementary Table 6; Figure 5A): TransE reaches an MRR of 0.15, while ComplEx, nsxComplEx (α = 0.5), ComplExBCE (BCE loss), and DistMult achieve 0.14, 0.13, 0.12, and 0.11, respectively.

We also retrained all six configurations on a uniformly random, stratified sample of 1.5 million triples, covering 194,006 entities, rather than the 148,244 entities in the storage-order subgraph. On this sparser random sample, absolute link-prediction scores drop substantially (ComplEx with square-root sampling MRR = 0.048; RotatE MRR = 0.043, Hits@10 = 0.088; TransE MRR = 0.034; DistMult MRR = 0.019; Supplementary Figure 2B). This drop reflects the lower mean node degree and larger share of sparsely connected entities. Thus, both sampling regimes exceed random-ranking baselines by more than two orders of magnitude and demonstrate that absolute embedding scores depend strongly on subgraph sampling density.

To illustrate exploratory hypothesis generation, we scored 8,923 named human genes in the trained RotatE model to identify novel associated_with_disease edges across six skeletal muscle disorders, excluding all edges already present in MuscleKG (including same_as equivalents). Among the top eight novel candidates per disorder (top 0.09%), independent NCBI PubMed queries found co-mentions for 7 of 48 candidates (14.6%, 95% confidence interval 6.1–27.8%), including FAS (rank 4, 7 papers) and FGFR1 (rank 5, 3 papers) for Duchenne muscular dystrophy, BAX (rank 7, 5 papers) for myasthenia gravis, and the CTD gene-family node AKT (rank 4, 7 papers) for dermatomyositis. Compared with 1 of 48 (2.1%) for degree-matched unlinked control genes across the same six disorders, this enrichment does not reach statistical significance (two-sided Fisher’s exact test, p = 0.059; Supplementary Data 5b), so all predicted links remain strictly hypothesis-generating.

### Entity linking evaluation

Benchmarking three entity-linking modes by exact matching, full-text indexing, and linking assisted by a large language model (LLM) on 150 tuning queries with known target nodes highlights clear accuracy differences (Supplementary Table 7). Both full-text indexing and LLM-assisted linking map 97.3% of entity mentions to their intended nodes, compared with 93.3% for exact matching.

Larger differences emerge in query coverage, defined as how often a mode returns at least one seed node. LLM-assisted linking returns a seed node for 96.7% of queries, outperforming full-text indexing (93.3%) and exact matching (76.7%). Overall, LLM-assisted linking achieves the highest query coverage while matching full-text indexing’s linking accuracy.

### KG-RAG evaluation across clinical, molecular, and external benchmarks

We first tested clinical KG-RAG performance on 712 muscle-disease multiple-choice questions from MedMCQA, MedQA, MMLU, and MedBullets, split into 150 tuning questions and 562 test questions (Supplementary Data 2). Across the 562 test questions, Llama 3.1 8B answers 83.2% correctly without graph evidence and 79.2% with retrieved triples (Figure 5B). In the paired replicate comparison, graph retrieval corrects 13 initially incorrect answers but reverses 35 initially correct answers (two-sided exact McNemar test, p = 0.002). The retriever returns graph evidence for 178 of the 562 test questions. On this subset, Phi-4 14B scores 86.0% without graph evidence and 87.1% with graph evidence, correcting two answers and reversing none (McNemar test, p = 0.5). Qwen 2.5 14B remains at 81.5% accuracy under both conditions.

Manual inspection of retrieved clinical triples reveals that graph edges frequently link a symptom or entity in the question stem to an incorrect distractor without resolving the true diagnosis, which the clinical presentation usually implies rather than states by name. As a result, molecular graph retrieval does not improve accuracy on textbook-style clinical questions where pretrained language models already achieve 77.9–83.5% unaided across all 562 questions (81.5–86.0% on the 178-question retrieved subset) (Figure 5B, Tier 1). Replacing literal stem matching with hypothesis-guided ontology-aware verification L4, inferring the implicit clinical entity first and then applying coverage-gated MuscleKG verification across all 562 test questions under a uniform single-turn prompt (Supplementary Data 7b). This eliminates the statistically significant Llama 3.1 8B drop (83.5% to 82.4%, −1.1 percentage points [pp], McNemar p = 0.109) and matches baseline accuracy on Qwen 2.5 14B (77.9% to 79.0%, +1.1 pp, p = 0.327) and Phi-4 14B (78.5% to 78.8%, +0.4 pp, p = 0.878).

To test MuscleKG on protein-level and cross-scale queries without database accession numbers or task-specific routing, we further evaluated blind natural-language retrieval on 200 questions spanning muscle-core proteins (n = 100) and non-muscle human proteins (n = 100). These questions cover four tasks: PhosphoSitePlus PTM sites, non-overlapping CORUM complex membership, HPA subcellular localization, and multi-hop CORUM co-subunit or DrugCentral drug-target reasoning (Tier 2; Table 6; Figure 5B, 5C; Supplementary Figure 3A, 3B; Supplementary Data 3). Using only natural protein names (no UniProt identifiers) and an unguided 45-triple mixed-relation budget across all molecular edge types, the retriever captures the target assertion in 89.0% of queries (86.0% for high-degree muscle proteins due to crowding around high-degree nodes, vs. 92.0% for non-muscle proteins). Despite this constraint, MuscleKG-RAG raises overall accuracy from 55.0% to 95.0% for Llama 3.1 8B, from 62.5% to 95.5% for Qwen 2.5 14B, and from 58.0% to 93.5% for Phi-4 14B. Improvements hold across both muscle-core proteins (55.0–64.0% to 90.0–92.0%) and non-muscle human proteins (55.0–61.0% to 97.0–99.0%), with the steepest gains on PTM sites (14.0–28.0% to 86.0%) and HPA subcellular localization (48.0–62.0% to 100%). All Tier 2 gains remain highly significant after Holm–Bonferroni correction across all 24 paired benchmark tests (Holm-adjusted p ≤ 1.2 × 10□□). In a separate temperature-sensitivity sweep on Llama 3.1 8B (Supplementary Data 7a), gains remained stable across sampling variance at temperature 0.0 (55.5% to 96.0%), and across three replicates at temperatures 0.3 and 0.7, with mean ± SD: 54.2% ± 2.8% to 94.5% ± 2.6% and 55.3% ± 0.3% to 94.8% ± 2.0%, respectively.

**Table 6:** Four-part KG-RAG benchmark across three local language models (Llama 3.1 8B, Qwen 2.5 14B, and Phi-4 14B; temperature 0). Tier 1 evaluates external clinical multiple-choice questions (MedMCQA, MedQA, MMLU, MedBullets; Llama 3.1 8B literal RAG reflects the 3-replicate mean). Tier 2 evaluates blind natural-language (NL) retrieval using canonical UniProt names and an unguided 45-triple budget across muscle-core and non-muscle proteins. Tier 3 evaluates identifier-grounded lookup and balanced abstention. External BiomixQA evaluates 306 five-choice SPOKE MCQs under shallow 1-hop (L1) and ontology-aware multi-hop (L4) traversal. All positive Tier 2, Tier 3, and BiomixQA L4 (Llama 3.1 8B and Phi-4 14B) gains remain significant after Holm–Bonferroni correction across 24 paired exact McNemar tests.

| **Tier & Benchmark** | **Model** | **n** | **No-RAG** | **MuscleKG-RAG** | **Δ (pp)** | **Corrected / Reversed** | **McNemar p** |
|---|---|---|---|---|---|---|---|
| Tier 1: Clinical Questions (Full) | Llama 3.1 8B | 562 | 83.2% | 79.2% | −4.0 | 13 / 35 | 2.1×10<sup>−3</sup> |
| Tier 1: Clinical Questions (Covered) | Qwen 2.5 14B | 178 | 81.5% | 81.5% | 0.0 | 3 / 3 | 1.0 |
| Tier 1: Clinical Questions (Covered) | Phi-4 14B | 178 | 86.0% | 87.1% | +1.1 | 2 / 0 | 0.50 |
| Tier 1: Clinical Questions (Hyp-L4) | Llama 3.1 8B | 562 | 83.5% | 82.4% | −1.1 | 2 / 8 | 0.11 |
| Tier 1: Clinical Questions (Hyp-L4) | Qwen 2.5 14B | 562 | 77.9% | 79.0% | +1.1 | 16 / 10 | 0.33 |
| Tier 1: Clinical Questions (Hyp-L4) | Phi-4 14B | 562 | 78.5% | 78.8% | +0.4 | 22 / 20 | 0.88 |
| Tier 2: Blind NL - Muscle-Core | Llama 3.1 8B | 100 | 55.0% | 92.0% | +37.0 | 38 / 1 | 1.5×10□<sup>1</sup>□ |
| Tier 2: Blind NL - Muscle-Core | Qwen 2.5 14B | 100 | 64.0% | 92.0% | +28.0 | 30 / 2 | 2.5×10□□ |
| Tier 2: Blind NL - Muscle-Core | Phi-4 14B | 100 | 58.0% | 90.0% | +32.0 | 38 / 6 | 9.4×10□□ |
| Tier 2: Blind NL - Non-Muscle | Llama 3.1 8B | 100 | 55.0% | 98.0% | +43.0 | 43 / 0 | 2.3×10<sup>−13</sup> |
| Tier 2: Blind NL - Non-Muscle | Qwen 2.5 14B | 100 | 61.0% | 99.0% | +38.0 | 38 / 0 | 7.3×10<sup>−12</sup> |
| Tier 2: Blind NL -Non-Muscle | Phi-4 14B | 100 | 58.0% | 97.0% | +39.0 | 40 / 1 | 3.8×10<sup>−11</sup> |
| Tier 3: Exact-ID Molecular + Abstain | Llama 3.1 8B | 200 | 61.0% | 99.0% | +38.0 | 76 / 0 | 2.6×10<sup>−23</sup> |
| Tier 3: Exact-ID Molecular + Abstain | Qwen 2.5 14B | 200 | 62.5% | 100.0% | +37.5 | 75 / 0 | 5.3×10<sup>−23</sup> |
| Tier 3: Exact-ID Molecular + Abstain | Phi-4 14B | 200 | 57.5% | 100.0% | +42.5 | 85 / 0 | 5.2×10□<sup>2</sup>□ |
| External BiomixQA (SPOKE, L1 shallow) | Llama 3.1 8B | 306 | 52.6% | 64.1% | +11.4 | 59 / 24 | 1.6×10□□ |
| External BiomixQA (SPOKE, L1 shallow) | Qwen 2.5 14B | 306 | 59.8% | 53.3% | −6.5 | 42 / 62 | 0.062 |
| External BiomixQA (SPOKE, L1 shallow) | Phi-4 14B | 306 | 57.5% | 59.8% | +2.3 | 54 / 47 | 0.55 |
| External BiomixQA (SPOKE, L4 ontology) | Llama 3.1 8B | 306 | 52.6% | 63.1% | +10.5 | 61 / 29 | 9.7×10□□ |
| External BiomixQA (SPOKE, L4 ontology) | Qwen 2.5 14B | 306 | 59.8% | 62.1% | +2.3 | 51 / 44 | 0.54 |
| External BiomixQA (SPOKE, L4 ontology) | Phi-4 14B | 306 | 57.5% | 68.0% | +10.5 | 54 / 22 | 3.1×10□□ |

To measure grounding accuracy and ability to avoid unsupported claims once entity linking succeeds, we evaluate 200 identifier-grounded muscle-protein questions (Tier 3; Table 6; Figures 5B and 5C). These questions span five tasks (40 each): PTM sites, CORUM complexes, HPA subcellular localizations, multi-hop co-subunits or drug targets, and a balanced abstention control where option D indicates insufficient curated evidence. Unaided models achieve 57.5–62.5% overall accuracy (20.0–22.5% on PTM sites and 62.5–67.5% on balanced abstention). Adding MuscleKG-RAG raises accuracy to 99.0% for Llama 3.1 8B and 100.0% for both Qwen 2.5 14B and Phi-4 14B, including 97.5–100.0% accuracy on the balanced abstention control and 100% source provenance citation or explicit abstention tagging across all 600 paired runs (Holm-adjusted p ≤ 1.1 × 10 ²¹; Supplementary Data 4).

To test cross-graph generalization on an external benchmark, we evaluate all 306 five-choice gene–disease questions from BiomixQA, a non-muscle set derived from SPOKE (Table 6; Supplementary Data 6). Unaided accuracy is 52.6% for Llama 3.1 8B, 57.5% for Phi-4 14B, and 59.8% for Qwen 2.5 14B. Shallow one-hop retrieval (L1) finds matching evidence for only 35% of questions and produces inconsistent shifts, raising Llama 3.1 8B to 64.1% and Phi-4 14B to 59.8% while dropping Qwen 2.5 14B to 53.3%. Expanding retrieval to ontology-aware multi-hop traversal with coverage-gated fallback (L4; Methods) increases evidence coverage to 79.7% (244/306) without altering any graph edge. Relative to the unaided baselines, L4 improves all three models, yielding significant gains for Llama 3.1 8B (63.1%, Holm-adjusted p = 9.7 × 10 ³) and Phi-4 14B (68.0%, Holm-adjusted p = 3.4 × 10 ³) and a non-significant gain for Qwen 2.5 14B (62.1%, reversing the L1 drop). Although a muscle-focused graph does not match SPOKE’s native coverage on SPOKE-derived oncology pairs, these findings demonstrate moderate cross-domain generalization when ontology-aware traversal restores coverage.

## Discussion

MuscleKG links a skeletal muscle core to protein-level granularity, including PTM sites, protein complexes, and interactions, within the broader human biological network. Edge-level source annotations, reference namespace mappings, and held-out link prediction support exploration and hypothesis generation, though connectivity alone does not establish biological validity or causality. Users can query MuscleKG via Cypher after Neo4j import or through the KG-RAG natural-language interface. Because KG-RAG relies on linking query mentions to graph nodes, it complements, rather than replaces, direct inspection of edges and source records.

Our four-part KG-RAG evaluation clarifies where graph retrieval helps language models and where it falls short. For textbook-style clinical questions (Tier 1), where pretrained models already score 77.9–83.5% across all 562 questions (81.5–86.0% on the 178-question retrieved subset), and the clinical stem usually implies the target diagnosis rather than naming it explicitly, molecular retrieval yields no net gain in accuracy. It can distract smaller models when incidental edges connect a stem finding to an incorrect option. In contrast, on protein-level and multiscale molecular queries that language models do not reliably memorize (such as PhosphoSitePlus PTM coordinates, HPA subcellular localizations, CORUM co-complex partners, and DrugCentral targets), MuscleKG-RAG achieves +33.0 to +40.0 percentage-point gains even under blind natural-language entity linking and unguided mixed-relation retrieval (Tier 2: 93.5–95.5%), with equally strong performance on non-muscle human proteins (97.0–99.0%). Retrieval recall drops slightly on muscle-core proteins (86.0% vs. 92.0% for non-muscle) because heavily studied muscle hubs such as titin and lamin A/C have many PTM and interaction edges that crowd fixed-size retrieval budgets. Once exact entity linking succeeds (Tier 3), all three models reach 99.0–100.0% accuracy with zero regressions and 97.5–100.0% balanced abstention accuracy, indicating that retrieval precision and hub budgeting dominate performance on graph-derived molecular lookups. Because Tiers 2 and 3 sample questions directly from MuscleKG assertions, they measure retrieval accuracy rather than independent knowledge discovery. We developed both L4 traversal variants as post-hoc diagnostics on the evaluation sets. Since Tier 2 queries use canonical UniProt protein names without accessions, they isolate unguided mixed-relation retrieval and crowding around high-degree nodes. In contrast, our entity-linker benchmark characterizes synonym and abbreviation resolution separately (Supplementary Table 7: 93.3% exact vs. 97.3% full-text and LLM-assisted linking). Likewise, on the external SPOKE-derived BiomixQA benchmark, switching from shallow 1-hop lookup to ontology-aware same_as and is_a traversal with coverage-gated fallback raised matching evidence from 35% to 79.7%. It produced positive shifts across all three models (statistically significant +10.5 pp gains on Llama 3.1 8B and Phi-4 14B), highlighting that ontology-aware traversal and multi-step diagnostic-inference agents are key to extending KG-RAG across clinical and out-of-domain queries. Significantly, all four KG-RAG evaluations used curated MuscleKG edges alone (without RotatE predicted-edge injection) and benchmarked against unaided 4-bit quantized 8B/14B local models rather than flat-file text-RAG (BM25/dense retrieval) or proprietary frontier models; benchmarking against text-RAG and evaluating predicted-edge injection remain important next steps.

Edge composition also shapes what users encounter during traversal. Because three relationship types (interacts_with, associated_with_disease, and expressed_in) account for 54.6% of the graph, mechanistic and causal edges remain comparatively sparse. Unconstrained retrieval or sampling naturally emphasizes association, expression, and interaction records unless queries explicitly filter by relationship type. Likewise, a path linking a disease to a gene and a drug target does not establish disease causation or therapeutic efficacy; users should evaluate each retrieved path in light of edge semantics and the source’s provenance.

Identifier modeling introduces a trade-off for downstream queries. Keeping equivalent ontology records as distinct nodes joined by same_as edges preserves native database identifiers, but queries anchored to a single node may miss edges attached to its ontology equivalents unless they also traverse same_as links. In addition, the current retriever caps expansion around hub nodes at 5,000 neighbors and penalizes path scores by 1 for each additional same_as hop (Methods; Supplementary Table 3). Although these safeguards bound runtime and prevent excessive graph expansion, they can limit visibility into evidence associated with very high-degree hubs or alternative ontology nodes.

Confidence filtering introduces recall–selectivity trade-offs: the 0.70 threshold retains 5,722,427 of 5,852,955 edges (97.8%) across all 31 relationship types (lowest retention: co_expressed_with at 23.5%; Supplementary Table 4). Because these cutoffs reflect pipeline defaults rather than calibrated biological boundaries, users adjusting thresholds should inspect per-relation distributions.

Embedding scores rank candidates within a single trained model rather than serving as calibrated probabilities or cross-model metrics and held-out link recovery does not constitute experimental proof. Subgraph sampling density strongly affects absolute scores (storage-order RotatE MRR = 0.21 over 148,244 entities versus uniform random stratified MRR = 0.043 over 194,006 entities), so reporting both regimes avoids overstating performance. MuscleKG’s modular ingestion assigns an ingest_tag to each import batch, allowing users to audit or roll back additions (Figure 2C, Figure 3). However, batch rollback does not guarantee that every update leaves all pre-existing graph properties unchanged.

Several limitations define clear priorities for subsequent releases. Name matching captures 3,007 muscle-named nodes and incident edges spanning 2.1% of the main build; these figures reflect explicitly muscle-named entries rather than total biological relevance, as much of MuscleKG provides shared human context. The current release also contains relatively few mechanistic and causal edges, omits Mutation nodes, and fails to improve accuracy on implicit-diagnosis clinical questions, despite strong gains on molecular benchmarks. Future releases will expand mechanistic data sources, reintroduce curated pathogenic genetic variants (e.g., ClinVar pathogenic/likely-pathogenic muscle variants critical for exon-skipping and RYR1/LMNA/TTN interpretation) into the released graph, filter variants only during embedding sampling, and refine retrieval filtering before language-model prompting. Together, these updates will strengthen MuscleKG as a modular resource for connecting molecular perturbations to skeletal muscle function and disease.

## Methods

### Dataset curation

We curated and integrated 27 public datasets spanning seven scales of human muscle biology. Source selection prioritizes databases with established relevance to skeletal muscle biology^23,27–52^ (Figure 3). We summarize per-type node counts (Table 1) and source-level contributions to every node and edge class (Supplementary Table 1). A structured catalog tracks each candidate database’s access level, muscle relevance, and ingestion priority, guiding ingestion of open-access datasets in priority order.

### Ontology design and structured data ingestion

A seven-layer ontology organizes MuscleKG from genomic elements to clinical phenotypes, providing a consistent schema across heterogeneous sources. Python Enum classes define and enforce all 18 node types and 31 edge types, ensuring that every ingested record conforms to a valid schema type. Specifically, Entity nodes (2,205) represent SIGNOR^38^ signaling families and unmapped chemical modulators, and Dataset nodes (5,335) represent HuBMAP^44^ tissue assay datasets linked to anatomical tissues.

MuscleKG draws its controlled vocabularies primarily from OBO Foundry ontologies: ChEBI for chemical entities^53^, GO for gene functions^42^, CL for cell types^54^, Uberon for anatomical structures^55^, Mondo for diseases^34^, HPO for clinical phenotypes^46^, and OBA for biological traits^56^. We chose these ontologies because they provide widely adopted standards across nearly all scales of human biology. Where direct equivalents exist, the pipeline maps MeSH terms^57^ from source databases onto these OBO vocabularies to establish a high-confidence backbone before ingesting additional datasets.

### Data processing

The ingestion pipeline links source entities to backbone ontologies strictly through exact identifier or exact label matching. It assigns a stable identifier only upon an exact match and never infers equivalences from text similarity or context. For datasets from existing knowledge graphs such as OREGANO^23^, we preserve the original curation standards and add manual review where needed. Although most upstream databases provide clean records, several sources (particularly those supplying Tissue nodes) require manual curation.

The pipeline serializes the assembled graph into two primary flat files: a node table containing one row per entity and an edge table containing one row per directed triple (subject, object, relationship). After standardizing all data into this tabular layout, an import script loads the files into Neo4j to support persistent, updatable graph queries (Table 2).

Graph construction, embedding training, and KG-RAG execution run on Python 3.11.17. NetworkX 3.4.2 builds the graph^58^, while PyVis 0.3.2^59^ and Graphviz 14.1.2 generate visualizations^60^. PyKEEN 1.11.1^61^ on PyTorch (CUDA 12.8; environment.yml pins PyTorch 2.7.0) trains the knowledge graph embeddings together with the pykeen-nsx negative-sampling extension (v1.2)^62^. Neo4j 2026.06.0 (Cypher 5) hosts the production graph^63^. Ollama 0.33.3 serves local inference for Llama 3.1 8B Instruct (llama3.1:latest)^64^, Qwen 2.5 14B (qwen2.5:14b)^65^, and Phi-4 14B (phi4:14b)^66^, all using Q4_K_M quantization at temperature 0 with an 8,192-token context window through Ollama. The repository provides full environment specifications in environment.yml, along with a minimal list of pipeline dependencies.

### Knowledge graph construction

In MuscleKG, each node denotes a single biological entity, and each edge encodes a directed relationship between two entities; the released graph contains 541,306 nodes and 5,852,955 edges (Tables 1 and 2). PyVis generates an interactive browser view, and the build pipeline exports nodes and relationships as flat files paired with a Cypher import script for Neo4j. We summarize relationship counts across all 31 edge types and seven biological scales (Supplementary Figure 1B).

MuscleKG represents cross-ontology equivalence explicitly using same_as edges rather than merging records into a single node. For instance, two equivalent disease entries from different vocabularies remain distinct nodes connected by a same_as link. During retrieval, matching either node exposes its counterpart or allows the query to traverse both neighborhoods, preserving source naming conventions while maintaining graph connectivity.

This same_as strategy has three known limitations. First, the retriever caps neighbor traversal for hub nodes with degree exceeding 5,000 (Supplementary Table 3); crossing a same_as edge into such a hub can surface numerous unrelated triples while leaving relevant targets unvisited. Second, because the retriever’s path scoring penalizes longer hop counts, traversing a same_as edge lowers the score even though the two endpoints represent the same biological entity. Third, keeping equivalent nodes separate introduces modest redundancy during embedding training, as duplicate representations converge to similar vectors while consuming parameter capacity.

### Knowledge graph embedding

To infer candidate relationships beyond curated edges, we trained knowledge graph embeddings in PyKEEN and integrated them into the KG-RAG workflow. The pipeline extracts triples (subject, object, relationship) with edge confidence ≥ 0.70 from Neo4j (Figure 4B) retaining 97.8% of edges (reflecting heuristic ingestion defaults assigned by the authors during pipeline construction, high-confidence STRING^51^ interactions at 0.95, ChEMBL^40^ at 0.72–0.82, ClinVar at 0.80, GWAS Catalog at 0.75, conservative BioGRID baseline at 0.70, and continuous STRING co_expressed_with scores at 0.40–0.99, rather than experimentally calibrated probabilities; Supplementary Table 4), then extracts 1.5 million triples across all 31 relationship types using power-law quotas either in Neo4j storage order (storage-order subgraph; 148,244 entities) or via uniform random stratified sampling (194,006 entities) to retain the natural edge distribution while including every relation type. A tunable exponent α controls this balance, with α = 1.0 matching observed relation frequencies and α = 0.0 sampling uniformly across types (Figure 4A). A PyKEEN TriplesFactory loads these triples, with inverse triples enabled to improve recall for asymmetric relations, and partitions them into 80/10/10 training, validation, and test splits using random seed 9 (Figure 4C).

**Figure 4.**
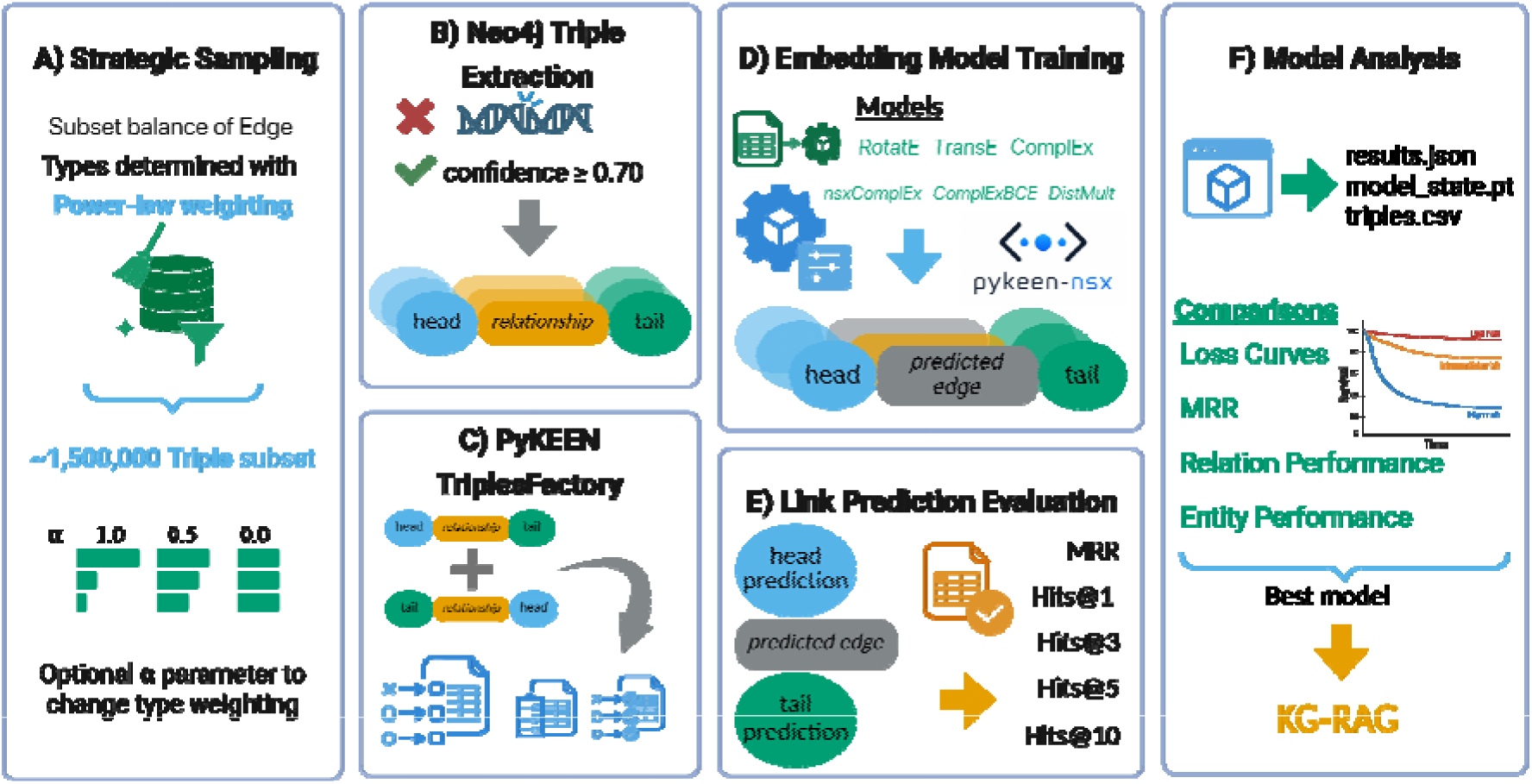
Knowledge graph embedding and link-prediction workflow. (A) Power-law strategic sampling of approximately 1.5 million triples balancing relationship types via a tunable exponent α (α = 1.0 preserves observed frequencies; α = 0.0 samples uniformly). (B) Extraction of high-confidence curated triples (confidence ≥ 0.70) from Neo4j. (C) Construction of a PyKEEN TriplesFactory with inverse triples and 80/10/10 train/validation/test splitting (seed 9). (D) Training of six embedding configurations across four model families (RotatE, TransE, ComplEx, nsxComplEx, ComplExBCE, and DistMult). (E) Held-out head and tail link-prediction evaluation using mean reciprocal rank (MRR) and Hits@K, with top-5% RotatE candidates available for query-time KG-RAG scoring. (F) Comparative loss, MRR, and per-relation analysis guiding downstream integration.

**Figure 5.**
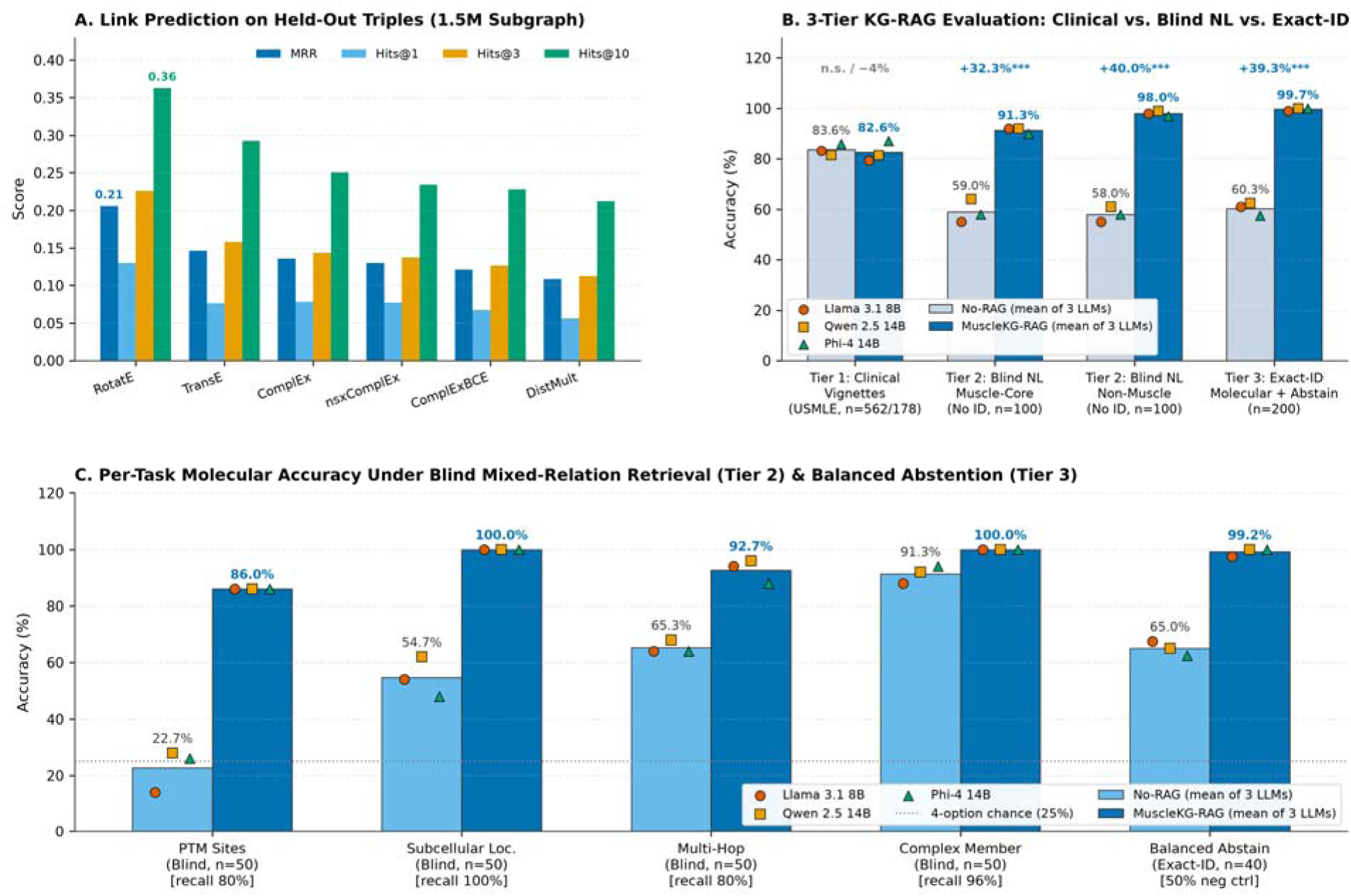
Held-out link-prediction performance and multiscale KG-RAG grounding across local language models. (A) Test-set MRR, Hits@1, Hits@3, and Hits@10 across six PyKEEN embedding configurations on the storage-order 1.5 million-triple subgraph (seed 9), where RotatE achieves the highest performance (MRR = 0.21, Hits@10 = 0.36). (B) Paired unaided versus MuscleKG-RAG accuracy across Llama 3.1 8B, Qwen 2.5 14B, and Phi-4 14B on Tier 1 clinical multiple-choice questions (n = 562 for Llama 3.1 8B; n = 178 retrieved subset for Qwen 2.5 14B and Phi-4 14B), Tier 2 blind natural-language molecular queries (n = 100 muscle-core, two-sided exact McNemar p ≤ 9.4 × 10□□; n = 100 non-muscle, p ≤ 3.8 × 10⁻¹¹), and Tier 3 identifier-grounded lookup and abstention (n = 200; 99.0–100.0%, 236 corrected and 0 reversed across 600 paired runs, p ≤ 5.3 × 10⁻²³). (C) Three-model mean per-task accuracy gains across PTM sites, CORUM complexes, HPA subcellular localization, 2-hop co-subunit/drug-target reasoning, and balanced 50/50 abstention.

We trained six configurations spanning four embedding families (RotatE, TransE, ComplEx, and DistMult; Supplementary Table 6) and selected the best model by validation MRR (Table 5; Figure 4D, 4E, and 4F). One variant (nsxComplEx) incorporates negative sampling from pykeen-nsx. RotatE attains the highest MRR. By modeling each relation as a rotation in complex vector space, RotatE accommodates symmetric interactions, antisymmetric causal edges, inverse pairs, and compositional multi-hop paths^67^. All models use an embedding dimension of 256, a learning rate of 0.0005, and the Adam optimizer (Supplementary Table 6).

### Knowledge graph retrieval-augmented generation

To support natural-language mechanistic queries, we built a KG-RAG pipeline that grounds LLM responses in evidence from MuscleKG. Because subgraph retrieval starts with one or more seed entities, an automated entity linker parses candidate mentions in each question and maps them to graph nodes. We evaluated three linking modes: exact dictionary matching against node names (fast and precise but sensitive to plurals and word-order changes), Neo4j full-text index lookup (more flexible but slower and prone to near-miss errors, such as mapping “Calpain-3” to “Calpain 1”), and LLM-assisted linking (which prompts the LLM to resolve biomedical terms, increasing query coverage at the cost of one additional LLM call per query; Supplementary Table 7). The Results section compares performance across these modes on the tuning set.

Once the linker resolves seed nodes, the pipeline answers each query in four steps. First, it queries Neo4j to extract a local subgraph extending up to two hops from each seed. Second, the trained RotatE model scores candidate edges across all 31 relationship types (Figure 4E), retaining only candidates ranking in the top 5% of predicted tail entities for a given (head, relationship) pair to place unbounded RotatE scores on a consistent percentile scale. Third, the pipeline groups curated and predicted triples by ontology hierarchy and explicitly tags every predicted edge, allowing the LLM to distinguish inferred links from curated assertions. Fourth, it submits the assembled context to a local Llama 3.1 8B model via Ollama at a temperature of 0 to minimize stochasticity and hallucinations^68^.

The system prompt restricts generation strictly to the supplied graph evidence. It instructs the model to cite the supporting triple for each claim, distinguish curated assertions from model predictions, and state explicitly when graph evidence is insufficient rather than extrapolating unsupported mechanisms. These constraints make coverage gaps explicit and reduce unsupported biological claims.

Clinical KG-RAG benchmarking uses 712 muscle-disease multiple-choice questions (MCQs) filtered from MedMCQA, MedQA, MMLU, and MedBullets^69–72^, partitioned into 150 tuning questions and 562 test questions. We evaluated each question both without graph context and with retrieved graph facts. In the graph-assisted arm, the model first generates an unaided response, then receives its initial answer alongside the highest-ranked curated facts for each option to decide whether to revise its choice. We score revisions from an incorrect to a correct option as corrected and shifts from a correct to an incorrect option as reversed.

To evaluate protein-level molecular reasoning and cross-domain generalization, we constructed two additional 200-question multiple-choice benchmarks (seed 9) from curated external assertions in MuscleKG (PhosphoSitePlus, CORUM, HPA, and DrugCentral). The benchmark generator excludes any CORUM complex name sharing token overlap with the target protein name to prevent string-matching shortcuts. In the blind generalization benchmark (Tier 2; 100 muscle-core and 100 non-muscle human proteins), the questions provide only natural protein names, without UniProt identifiers. A blind entity linker matches mentions against Neo4j protein names, and an unguided retriever extracts a fixed 45-triple mixed-relation neighborhood without access to the task label. In the identifier-grounded benchmark (Tier 3; 200 muscle-protein questions, 40 per task, including a balanced 50/50 positive–negative abstention control, where option D indicates insufficient curated evidence), questions include the UniProt accession to assess grounding fidelity and resistance to hallucination. We ran both benchmarks in paired No-RAG versus MuscleKG-RAG arms at temperature 0 across Llama 3.1 8B, Qwen 2.5 14B, and Phi-4 14B via Ollama, assessing the significance of the differences with two-sided exact McNemar tests. For external cross-graph validation on BiomixQA (306 five-choice MCQs from SPOKE), we compared shallow 1-hop retrieval (L1: Gene same_as to associated_with_disease) against ontology-aware multi-hop traversal (L4: Gene same_as to associated_with_disease, associated_with_trait, and associated_with_phenotype, followed by Disease same_as and 1–2-hop Disease is_a parent roll-up with coverage-gated fallback). For Tier 1 clinical questions (n = 562), we additionally tested hypothesis-guided L4 verification, in which the model first infers 1–3 implied clinical entities, then queries MuscleKG with coverage gating.

### Data serialization and release

MuscleKG is freely available, and we deposit the release tables, Neo4j Cypher import scripts, benchmark sets, and reproducible build scripts with retrieval instructions for upstream sources at Zenodo (https://doi.org/10.5281/zenodo.24633078) (Supplementary Data 1). Releases follow Findable, Accessible, Interoperable, and Reusable (FAIR) principles and semantic versioning (v1.0.0), and include an Apache Parquet export utility, a one-command sample verification workflow, and a structured automation guide.

The node table stores one row per entity. Core fields include canonical_node_id, entity_type, name, and source, while the remaining columns record cross-reference identifiers and label-quality metadata (Supplementary Table 8). The pipeline pulls canonical_node_id, entity_type, and name directly from the database listed in source.

The edge table stores one row per directed relationship, including source_node_id, target_node_id, predicate, assertion_id, confidence_mean, evidence_count, pmid_count (Supplementary Table 5), evidence_tier, corroboration_level, and source. During Neo4j import, the supplied scripts append the post-build drug-indication and bridging layer (34,392 edges: 34,133 post-build drug edges from DrugCentral, SIDER, and OREGANO plus 259 IdentifierBridge same_as edges), yielding the 5,852,955 total edges reported here. Both tables also include post-build provenance fields: ingested_by, ingest_tag, source_dbs, source_version, assertion_layer, source_resolution, and note (Supplementary Table 8).

## Statistics and reproducibility

We trained each embedding configuration once under a fixed random seed of 9, applying the same seed across triple sampling, dataset splitting, and model initialization. Evaluation scores link prediction on the held-out test split (10% of sampled triples) using mean reciprocal rank and Hits@N. External NCBI PubMed edge validation (160 true edges versus 80 negative-control pairs) used a two-sided Fisher’s exact test. We benchmarked entity-linking modes on 150 tuning queries with known target nodes. We tested paired KG-RAG versus unaided outcomes on identical questions using two-sided exact McNemar tests, with Holm–Bonferroni multiple-testing adjustment across all 24 paired benchmark comparisons. We evaluated temperature sensitivity on Tier 2 (Llama 3.1 8B) across three independent replicates each at temperatures 0.3 and 0.7.

## Data availability

We deposit the MuscleKG release tables, Neo4j Cypher import scripts, triple splits, benchmark sets, and reproducible build scripts with retrieval instructions for upstream databases at Zenodo (https://doi.org/10.5281/zenodo.24633078). All benchmark evaluation datasets and validation outputs are provided in Supplementary Data 1–7b.

## Code availability

All source code for constructing MuscleKG, training knowledge graph embeddings, loading the graph into Neo4j, and running the KG-RAG pipeline is publicly available at https://github.com/dokhlab/MuscleKG under the MIT license. Fixing the random seed to 9 for triple sampling, train/validation/test splitting, and parameter initialization enables rerunning the pipeline on the released triples to reproduce the reported splits and metrics (Table 5). Supplementary Table 6 lists all embedding hyperparameters.

## Acknowledgements

This work was supported by the NIH grants R35 GM134864 and 1R01 AT012053 to N.V.D.

## Author contributions

S.E. and O.C.S. contributed equally to this work. S.E., O.C.S., and N.V.D. conceived and designed the study. S.E. and O.C.S. curated the datasets, constructed MuscleKG, performed the embedding and KG-RAG benchmarks, and analyzed the results. S.E., O.C.S., and N.V.D. wrote and revised the manuscript. N.V.D. supervised the project and acquired funding. All authors read and approved the final manuscript.

