## Supplementary Information for "MuscleKG: An Integrative Knowledge Graph Framework for Muscle Biology"

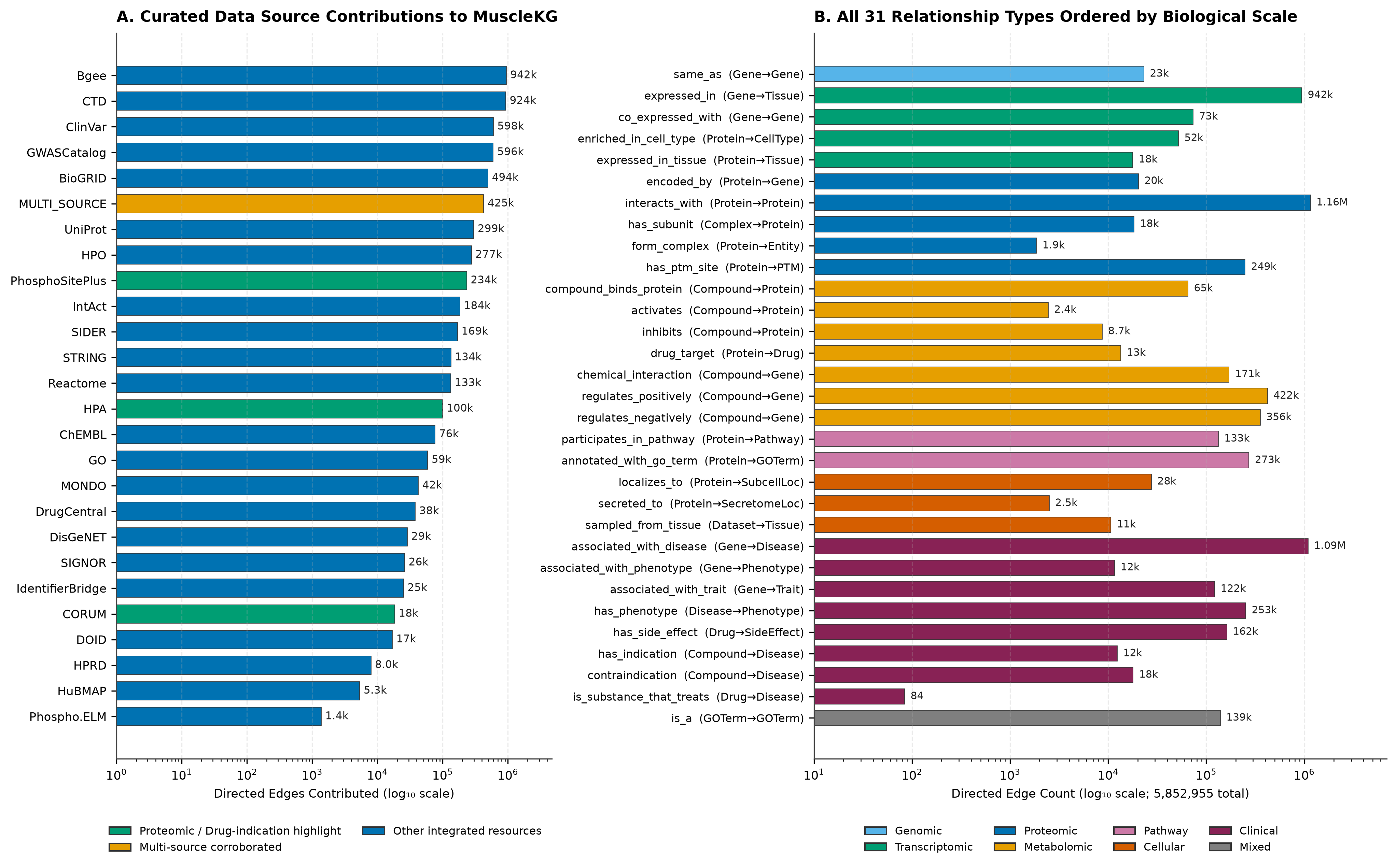

**Supplementary Figure 1: Curated data source contributions and relationship composition of MuscleKG.** (A) Directed edges contributed by each integrated resource (log₁₀ scale; MULTI_SOURCE denotes edges corroborated across multiple databases; proteomic and drug-indication resources highlighted in green). (B) All 31 directed relationship types in MuscleKG (5,852,955 edges total), ordered and colored by biological scale (Genomic through Clinical and Mixed ontology hierarchy) with primary source-to-target entity types shown in parentheses.

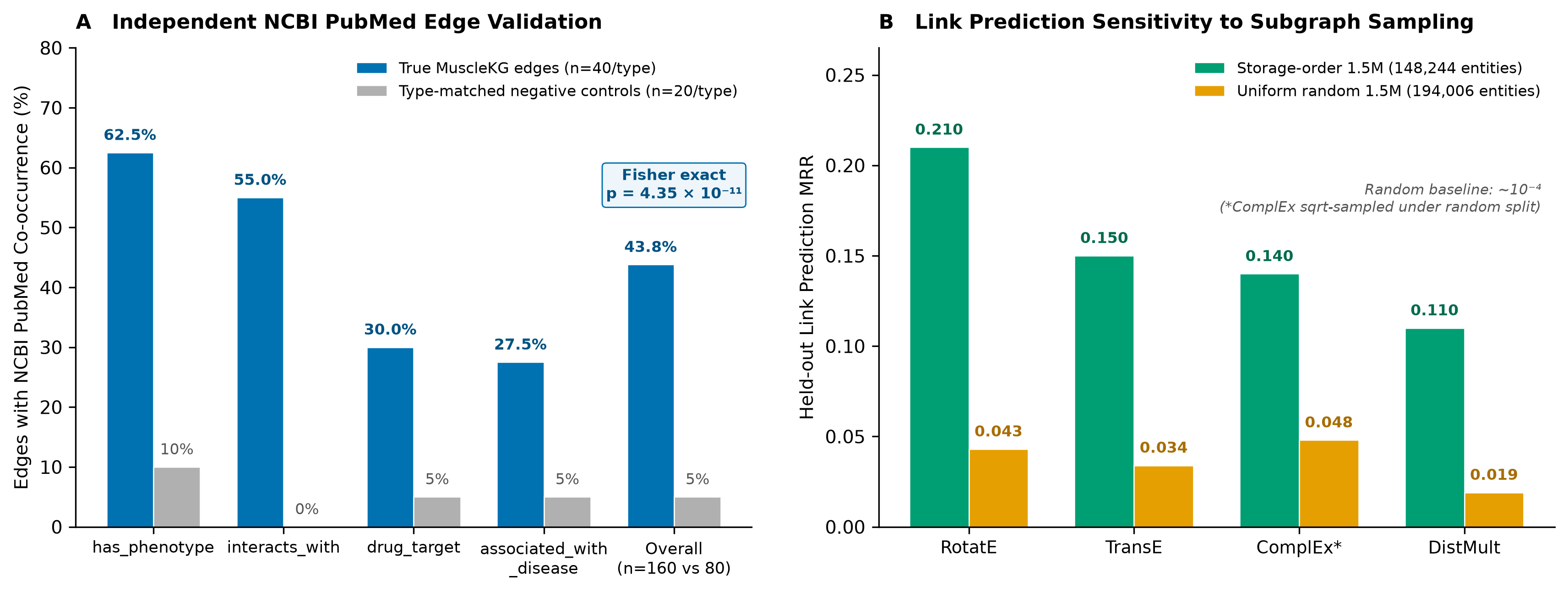

**Supplementary Figure 2: External literature validation and link-prediction sampling sensitivity.** (A) Independent NCBI PubMed title/abstract co-occurrence across a stratified sample of 160 true MuscleKG edges (40 each for has_phenotype, interacts_with, drug_target, and associated_with_disease) versus 80 type-matched negative-control pairs absent from the graph (43.8% vs. 5.0%; two-sided Fisher's exact test, p = 4.35 × 10⁻¹¹). (B) Held-out link-prediction mean reciprocal rank (MRR) across embedding families on the storage-order 1.5 million triple subgraph (148,244 entities) versus a uniformly random stratified 1.5 million sample (194,006 entities); both regimes exceed the random-ranking baseline (~10⁻⁴) by more than two orders of magnitude.

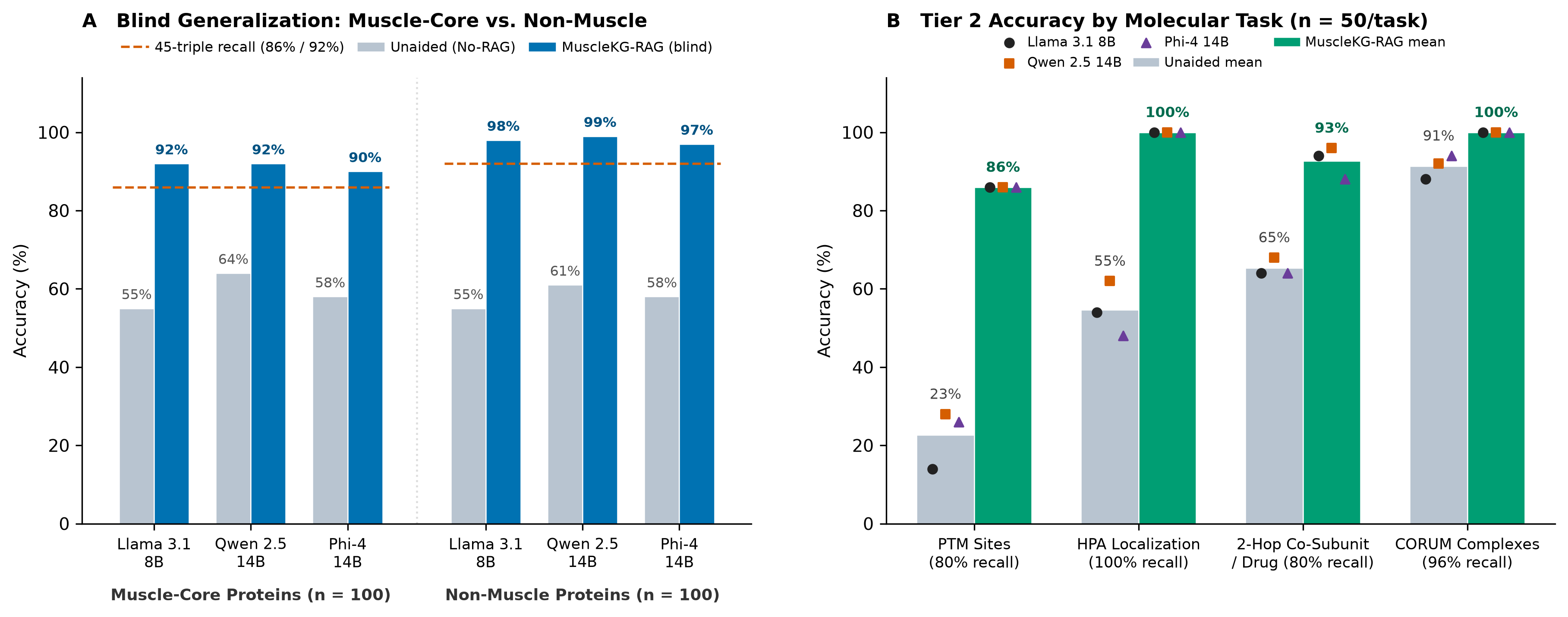

**Supplementary Figure 3: Tier 2 blind natural-language generalization benchmark (n = 200).** (A) Paired Unaided (No-RAG) versus MuscleKG-RAG accuracy across Llama 3.1 8B, Qwen 2.5 14B, and Phi-4 14B on muscle-core proteins (n = 100) and non-muscle human proteins (n = 100) using natural protein names without UniProt accessions and an unguided 45-triple mixed-relation budget; dashed orange lines mark the 45-triple budget recall (86% muscle-core due to crowding around high-degree nodes vs. 92% non-muscle). (B) Per-task accuracy breakdown across PTM sites (PhosphoSitePlus), subcellular localization (HPA), 2-hop co-subunit/drug-target reasoning, and non-overlapping CORUM complexes (n = 50 per task), showing 3-model means (bars) and individual model accuracies (markers).

Supplementary Table 1: Contribution of each source to MuscleKG (541,306 nodes; 5,852,955 edges). The 28 rows comprise 26 primary external sources plus MULTI_SOURCE (424,608 corroborated main-build edges) and IdentifierBridge (25,112 internal cross-ontology mapping edges); the 27th external dataset, OREGANO, contributes post-build drug-indication edges detailed in Supplementary Data 1.

| **Source** | **Nodes (n)** | **Node types** | **Edges (n)** | **Relationship types** |
| --- | --- | --- | --- | --- |
| Bgee | 23,871 | Gene; Tissue; CellType | 942,231 | expressed_in |
| CTD | 16,125 | Compound; Gene | 924,464 | regulates_positively; regulates_negatively; chemical_interaction |
| ClinVar | 14,442 | Disease; Gene | 597,603 | associated_with_disease; associated_with_phenotype |
| GWAS Catalog | 22,408 | Gene; Disease; Trait | 595,843 | associated_with_disease; associated_with_trait; associated_with_phenotype |
| BioGRID | 77 | Protein | 493,879 | interacts_with |
| MULTI_SOURCE | 0 | - | 424,608 | interacts_with; associated_with_disease; has_indication; associated_with_phenotype |
| UniProt | 46,478 | Gene; Protein; PTM | 299,030 | annotated_with_go_term; encoded_by; has_ptm_site |
| HPO | 19,490 | Phenotype; Disease | 276,751 | has_phenotype; is_a |
| PhosphoSitePlus | 233,580 | PTM | 233,580 | has_ptm_site |
| IntAct | 3,711 | Protein | 183,961 | interacts_with |
| SIDER | 7,490 | SideEffect; Drug | 168,693 | has_side_effect; has_indication; same_as; is_substance_that_treats |
| STRING | 0 | - | 133,909 | co_expressed_with; interacts_with |
| Reactome | 2,802 | Pathway | 132,783 | participates_in_pathway |
| HPA | 2,178 | Protein; CellType; SubcellularLocation; Tissue; SecretomeLocation | 100,038 | enriched_in_cell_type; localizes_to; expressed_in_tissue; secreted_to |
| ChEMBL | 39,810 | Compound | 76,333 | compound_binds_protein; inhibits; activates |
| GO | 38,738 | GOTerm | 58,798 | is_a |
| MONDO | 26,710 | Disease | 42,404 | is_a; same_as |
| DrugCentral | 2,184 | Drug | 37,968 | contraindication; drug_target; has_indication |
| DisGeNET | 5,338 | Disease; Gene | 28,731 | associated_with_disease |
| SIGNOR | 2,258 | Entity; Protein | 26,159 | regulates_positively; regulates_negatively; form_complex |
| IdentifierBridge | 0 | - | 25,112 | same_as; sampled_from_tissue; is_a |
| CORUM | 5,493 | Complex; Protein | 18,371 | has_subunit |
| DOID | 12,014 | Disease | 16,915 | is_a |
| HPRD | 7,969 | PTM | 7,969 | has_ptm_site |
| HuBMAP | 5,358 | Dataset; Tissue | 5,339 | sampled_from_tissue |
| Phospho.ELM | 1,379 | PTM | 1,379 | has_ptm_site |
| Bouhaddou et al. (2020) | 104 | PTM | 104 | has_ptm_site |
| Entrez | 1,299 | Gene | 0 | - |

Supplementary Table 2: Reference-namespace coverage per node type: the number and share of nodes whose canonical identifier belongs to the type's governing ontology or database namespace, before and after following same_as links, and the namespaces of the unresolved nodes. Supports the ontology coverage subsection of Results.

| **Node type** | **Reference namespace** | **Namespace type** | **Nodes (n)** | **Direct resolved (n)** | **Direct (%)** | **With same_as (n)** | **With same_as (%)** | **Unresolved namespaces** |
| --- | --- | --- | --- | --- | --- | --- | --- | --- |
| Gene | Ensembl | database identifier | 62,907 | 23,241 | 36.9 | 42,496 | 67.6 | gene symbol 39,666 |
| Protein | UniProt | database identifier | 25,985 | 25,352 | 97.6 | 25,352 | 97.6 | HPA hashed id (no UniProt match) 633 |
| PTM | UniProt site (PTM) | database identifier | 248,970 | 248,970 | 100.0 | 248,970 | 100.0 | - |
| Complex | CORUM | database identifier | 5,473 | 5,473 | 100.0 | 5,473 | 100.0 | - |
| Compound | ChEMBL | database identifier | 50,795 | 39,810 | 78.4 | 39,810 | 78.4 | MeSH 10,985 |
| Drug | DrugCentral | database identifier | 3,614 | 2,184 | 60.4 | 2,999 | 83.0 | PubChem CID (SIDER) 1,430 |
| Entity | ChEBI | OBO ontology | 2,205 | 990 | 44.9 | 990 | 44.9 | SIGNOR 848; CID 203; URS 136; DB 25; SID 3 |
| Pathway | Reactome | database identifier | 2,802 | 2,802 | 100.0 | 2,802 | 100.0 | - |
| GOTerm | GO | OBO ontology | 38,738 | 38,738 | 100.0 | 38,738 | 100.0 | - |
| CellType | CL | OBO ontology | 222 | 18 | 8.1 | 18 | 8.1 | HPA_CELLTYPE 204 |
| SubcellularLocation | - | source vocabulary | 49 | 0 | - | 0 | - | HPA_SUBCELLULAR 49 |
| SecretomeLocation | - | source vocabulary | 10 | 0 | - | 0 | - | HPA_SECRETOME 10 |
| Tissue | UBERON | OBO ontology | 672 | 310 | 46.1 | 569 | 84.7 | source tissue name 325; HPA_TISSUE 37 |
| Dataset | HuBMAP | database identifier | 5,335 | 5,335 | 100.0 | 5,335 | 100.0 | - |
| Disease | MONDO | OBO ontology | 62,115 | 26,710 | 43.0 | 29,366 | 47.3 | DOID 12,014; MEDGEN 11,824; EFO 7,289; UMLS 4,034; OMIM 139; DECIPHER 47 … |
| Phenotype | HP | OBO ontology | 19,425 | 19,425 | 100.0 | 19,425 | 100.0 | - |
| SideEffect | UMLS | terminology | 6,060 | 6,060 | 100.0 | 6,060 | 100.0 | - |
| Trait | OBA | OBO ontology | 5,929 | 5,836 | 98.4 | 5,836 | 98.4 | GO 75; ORPHANET 9; NCIT 3; GSSO 2; PATO 2; HANCESTRO 1 … |
| All 18 node types (total) | - | All | 541,306 | 451,254 | 83.4 | 474,239 | 87.6 | - |
| OBO Foundry subset (7 types) | - | OBO Foundry | 129,306 | 92,027 | 71.2 | 94,942 | 73.4 | - |

Supplementary Table 3: Degree statistics by node type. This table addresses the hub-node behavior described in Methods (Knowledge Graph Construction), where nodes with degree above 5,000 can flood the retriever.

| **Node type** | **Nodes (n)** | **Mean degree** | **SD** | **Min** | **Max** | **Mean out-degree** | **Mean in-degree** | **Nodes > 5,000 deg (n)** |
| --- | --- | --- | --- | --- | --- | --- | --- | --- |
| Tissue | 672 | 1,362.49 | 1,664.88 | 1 | 8,075 | 0.39 | 1,362.11 | 1 |
| SubcellularLocation | 49 | 564.31 | 1,200.65 | 2 | 6,247 | 0.00 | 564.31 | 2 |
| CellType | 222 | 485.19 | 947.37 | 10 | 5,683 | 0.00 | 485.19 | 1 |
| SecretomeLocation | 10 | 250.50 | 250.06 | 38 | 780 | 0.00 | 250.50 | 0 |
| Protein | 25,985 | 124.98 | 214.45 | 1 | 4,766 | 76.06 | 48.92 | 0 |
| Gene | 62,907 | 52.29 | 85.20 | 1 | 4,391 | 35.80 | 16.49 | 0 |
| Drug | 3,614 | 51.03 | 90.36 | 1 | 840 | 47.08 | 3.95 | 0 |
| Pathway | 2,802 | 47.39 | 138.66 | 1 | 2,543 | 0.00 | 47.39 | 0 |
| SideEffect | 6,060 | 26.84 | 85.94 | 1 | 1,208 | 0.04 | 26.79 | 0 |
| Disease | 62,115 | 24.10 | 268.98 | 1 | 18,434 | 5.03 | 19.07 | 51 |
| Trait | 5,929 | 20.55 | 196.38 | 1 | 11,823 | 0.00 | 20.55 | 1 |
| Compound | 50,795 | 20.17 | 314.12 | 1 | 25,168 | 20.17 | 0.00 | 35 |
| Phenotype | 19,425 | 16.07 | 75.20 | 1 | 4,190 | 1.22 | 14.85 | 0 |
| GOTerm | 38,738 | 10.08 | 74.64 | 1 | 5,695 | 1.52 | 8.56 | 4 |
| Entity | 2,205 | 5.49 | 12.73 | 1 | 362 | 2.58 | 2.92 | 0 |
| Complex | 5,473 | 3.36 | 4.50 | 1 | 129 | 3.36 | 0.00 | 0 |
| Dataset | 5,335 | 2.00 | 0.06 | 2 | 4 | 2.00 | 0.00 | 0 |
| PTM | 248,970 | 1.00 | 0.00 | 1 | 1 | 0.00 | 1.00 | 0 |

Supplementary Table 4: Confidence statistics per relationship type, supporting the 0.70 confidence floor applied during triple extraction and subgraph retrieval. Note: 259 post-build IdentifierBridge same_as edges lack confidence_mean (22,902 of 23,161 same_as edges scored).

| **Relationship type** | **Edges (n)** | **Mean confidence** | **SD** | **Min** | **Max** |
| --- | --- | --- | --- | --- | --- |
| same_as | 22,902 | 0.992 | 0.004 | 0.990 | 1.000 |
| participates_in_pathway | 132,783 | 0.940 | 0.029 | 0.860 | 0.950 |
| localizes_to | 27,651 | 0.908 | 0.073 | 0.460 | 0.970 |
| encoded_by | 20,380 | 0.900 | 0.000 | 0.900 | 0.900 |
| contraindication | 17,995 | 0.900 | 0.000 | 0.900 | 0.900 |
| has_indication | 12,407 | 0.885 | 0.066 | 0.750 | 0.950 |
| secreted_to | 2,505 | 0.863 | 0.113 | 0.440 | 0.980 |
| has_phenotype | 252,987 | 0.860 | 0.000 | 0.860 | 0.860 |
| is_a | 139,308 | 0.850 | 0.004 | 0.850 | 0.950 |
| is_substance_that_treats | 84 | 0.850 | 0.000 | 0.850 | 0.850 |
| has_ptm_site | 248,970 | 0.840 | 0.000 | 0.840 | 0.840 |
| expressed_in_tissue | 17,797 | 0.835 | 0.103 | 0.680 | 0.940 |
| compound_binds_protein | 65,204 | 0.820 | 0.000 | 0.820 | 0.820 |
| inhibits | 8,682 | 0.820 | 0.000 | 0.820 | 0.820 |
| annotated_with_go_term | 272,712 | 0.820 | 0.000 | 0.820 | 0.820 |
| activates | 2,447 | 0.820 | 0.003 | 0.720 | 0.820 |
| enriched_in_cell_type | 52,085 | 0.819 | 0.098 | 0.370 | 0.910 |
| sampled_from_tissue | 10,678 | 0.810 | 0.110 | 0.700 | 0.920 |
| has_subunit | 18,371 | 0.800 | 0.000 | 0.800 | 0.800 |
| form_complex | 1,859 | 0.800 | 0.000 | 0.800 | 0.800 |
| drug_target | 13,472 | 0.800 | 0.000 | 0.800 | 0.800 |
| expressed_in | 942,231 | 0.780 | 0.004 | 0.720 | 0.780 |
| associated_with_disease | 1,094,498 | 0.773 | 0.046 | 0.500 | 0.955 |
| associated_with_phenotype | 11,658 | 0.751 | 0.007 | 0.750 | 0.800 |
| associated_with_trait | 121,858 | 0.750 | 0.000 | 0.750 | 0.750 |
| regulates_positively | 421,522 | 0.723 | 0.015 | 0.720 | 0.800 |
| regulates_negatively | 355,969 | 0.722 | 0.013 | 0.720 | 0.800 |
| chemical_interaction | 171,273 | 0.720 | 0.000 | 0.720 | 0.720 |
| interacts_with | 1,156,672 | 0.716 | 0.058 | 0.700 | 0.950 |
| has_side_effect | 162,364 | 0.700 | 0.000 | 0.700 | 0.700 |
| co_expressed_with | 73,372 | 0.590 | 0.166 | 0.400 | 0.990 |

Supplementary Table 5: PubMed identifier traceability by relationship type: the number and percentage of edges carrying at least one supporting PMID. The remaining 20 relationship types carry 0 PubMed identifiers.

| **Relationship type** | **Edges (n)** | **Edges with PMID (n)** | **Edges with PMID (%)** |
| --- | --- | --- | --- |
| interacts_with | 1,156,672 | 1,095,913 | 94.75 |
| associated_with_disease | 1,094,498 | 463,179 | 42.32 |
| regulates_positively | 421,522 | 421,522 | 100.00 |
| regulates_negatively | 355,969 | 355,969 | 100.00 |
| has_phenotype | 252,987 | 105,210 | 41.59 |
| has_ptm_site | 248,970 | 58,012 | 23.30 |
| chemical_interaction | 171,273 | 171,273 | 100.00 |
| associated_with_trait | 121,858 | 121,858 | 100.00 |
| has_subunit | 18,371 | 18,371 | 100.00 |
| associated_with_phenotype | 11,658 | 11,451 | 98.22 |
| form_complex | 1,859 | 1,859 | 100.00 |
| Total (11 PMID-backed types) | 3,855,637 | 2,824,617 | 73.26 |

Supplementary Table 6A: Embedding-training settings shared by the six configurations in Table 5 (PyKEEN 1.11.1; single seed, 9).

| **Setting** | **Value** | **Notes** |
| --- | --- | --- |
| Embedding dimension | 256 | Same for entities and relations |
| Optimizer | Adam | - |
| Learning rate | 5e-4 | - |
| Batch size | 1024 | - |
| Max epochs | 100 | Early stopping can end training sooner (Supplementary Table 6B) |
| Negative sampler | PyKEEN basic sampler | pykeen-nsx for the nsxComplEx configuration |
| Early stopping - check frequency | every 5 epochs | - |
| Early stopping - patience | 3 | - |
| Early stopping - relative delta | 1e-4 on validation MRR | - |
| Train/val/test split | 80% / 10% / 10% | - |
| Split seed | 9 | Single seed per configuration |
| Triples source | Neo4j (bolt), confidence_mean ≥ 0.70 | Confidence floor 0.70; 1.5-million-triple target, stratified across relation types by α |
| PyKEEN version | 1.11.1 | Trained on PyTorch 2.11.0 (CUDA 12.8), NVIDIA RTX 5070 Ti; the released environment pins PyTorch 2.7.0 |
| Training-graph size | 1,499,982 triples; 148,244 entities; 31 relation types | α = 1 sample; the α = 0.5 sample has 1,499,992 triples and 205,012 entities |

Supplementary Table 6B: Per-configuration settings and test-set metrics for the six configurations in Table 5. α sets how the 1.5-million-triple budget is split across relation types (1 = proportional to edge count, 0.5 = square root).

| **Setup** | **Model** | **Loss** | **Loss parameters** | **Negatives** | **Regularizer** | **α** | **Epochs** | **Early stop** | **Best epoch** | **MRR** | **Hits@1** | **Hits@3** | **Hits@5** | **Hits@10** |
| --- | --- | --- | --- | --- | --- | --- | --- | --- | --- | --- | --- | --- | --- | --- |
| linearRotatE | RotatE | NSSALoss | margin 9.0, temperature 1.0, mean | 128 | none | 1 | 100 | no | 95 | 0.206 | 0.130 | 0.226 | 0.281 | 0.363 |
| linearTransE | TransE | NSSALoss | margin 9.0, temperature 1.0, mean | 128 | none | 1 | 100 | no | 90 | 0.147 | 0.076 | 0.158 | 0.210 | 0.293 |
| nsxComplEx | ComplEx | BCEWithLogitsLoss | mean | 64 | L2 (PyKEEN default) | 0.5 | 95 | yes | 80 | 0.130 | 0.077 | 0.137 | 0.174 | 0.234 |
| complex_alpha1_pipeline | ComplEx | BCEWithLogitsLoss | mean | 64 | L2 (PyKEEN default) | 1 | 95 | yes | 80 | 0.136 | 0.078 | 0.143 | 0.185 | 0.251 |
| linearComplExBCE | ComplEx | BCEWithLogitsLoss | mean | 128 | L2 (PyKEEN default) | 1 | 100 | no | 100 | 0.121 | 0.068 | 0.127 | 0.164 | 0.228 |
| distmult_alpha1_pipeline | DistMult | BCEWithLogitsLoss | mean | 64 | none (explicitly disabled) | 1 | 45 | yes | 30 | 0.108 | 0.056 | 0.112 | 0.149 | 0.212 |

Supplementary Table 7: Seed linker scores. The KG-RAG requires a seed, the node where the model begins its search. A seed is correctly linked when the linker matches it to the intended node in the graph. We score the three linker modes on a tuning set of 150 questions. Correctly linked (%) is calculated over mentions linked to a graph node, whereas Nodes linked (%) is calculated over all target mentions in the 150 tuning queries.

| **Linker mode** | **Queries (n)** | **Questions seeded (%)** | **Mean seeds per question** | **Nodes linked (%)** | **Correctly linked (%)** |
| --- | --- | --- | --- | --- | --- |
| Exact dictionary (dict) | 150 | 76.7 | 1.40 | 92.7 | 93.3 |
| Full-text index (fulltext) | 150 | 93.3 | 3.99 | 97.0 | 97.3 |
| LLM-assisted (llm) | 150 | 96.7 | 7.79 | 97.0 | 97.3 |

Supplementary Table 8: Node and edge properties in the released tables, grouped as identity, evidence, provenance, and bookkeeping. Coverage is the number and share of nodes (541,306) or edges (5,852,955) that carry the property in the current graph.

| **Property** | **Group** | **On** | **Type** | **Meaning** | **Example** | **Coverage (n)** | **Coverage (%)** |
| --- | --- | --- | --- | --- | --- | --- | --- |
| canonical_node_id | identity | node | string | Unique key, <Type>:<standard id>; edges are matched to nodes on it. | Disease:umls:C0001627; Drug:CID100004991; Tissue:UBERON:0002106 | 541,306 | 100.0 |
| entity_type | identity | node | string | One of the 18 node types; equals the node label. | Gene, Protein, Drug, Disease, Tissue, … | 541,306 | 100.0 |
| name | identity | node | string | Human-readable display name (all 248,970 PTM sites are named; only one legacy node, Gene:NA, lacks a name). | DMD; pyridostigmine | 541,305 | >99.9 |
| assertion_id | identity | edge | string | Pipeline id of the assertion; edges are merged on it when re-loaded. | ASR:e7b023f5a9169d28e8e2 | 5,852,696 | >99.9* |
| confidence_mean | evidence | edge | float | Confidence in the fact, 0.37–1.0; mostly a per-relation constant. | 0.82 (ChEMBL binding) | 5,852,696 | >99.9* |
| evidence_count | evidence | edge | int | Number of evidence records behind the edge. | 1 | 5,852,696 | >99.9* |
| pmid_count | evidence | edge | int | Number of PubMed ids supporting the edge (0 where none). | 0; 1 | 5,852,696 | >99.9* |
| evidence_tier | evidence | edge | string | Categorical evidence class; database_backed on ≈95% of edges. | database_backed | 5,852,696 | >99.9* |
| corroboration_level | evidence | edge | string | How many independent sources agree. | single_source; multi_source | 5,852,696 | >99.9* |
| support_score | evidence | edge | float | Pipeline support score. | 1.143147 | - | - |
| evidence_type | evidence | edge | string | Kind of evidence. | database_backed; deterministic_id_mapping | - | - |
| source | provenance | node | string | Database the node came from (25 values). | Bgee; PhosphoSitePlus; UniProt; MONDO | 541,306 | 100.0 |
| source | provenance | edge | string | Primary database; MULTI_SOURCE when several agree; IdentifierBridge for pipeline-made identifier equivalences. DerivedRepair restamped to ChEMBL. | ChEMBL; MULTI_SOURCE (424,608); IdentifierBridge (25,112) | 5,852,955 | 100.0 |
| source_dbs | provenance | edge | list | Every contributing database, set on the drug-indication edges added after the main build (DrugCentral, OREGANO, SIDER); absent on main-build edges, including their MULTI_SOURCE edges, whose contributing databases are recorded in source only. | [DrugCentral, SIDER] | 34,133 | 0.6 |
| source_version | provenance | edge | string | Release of the source, or version_unrecoverable. | 36; ClinVar_2026-02-12; version_unrecoverable | 5,818,563 | 99.4 |
| source_resolution | provenance | edge | string | How source was decided. | from_evidence_merged; deterministic_bridge; fallback_original_predicate; pair_match_evidence_merged | - | - |
| assertion_layer | provenance | edge | string | What source said before we corrected it - audit trail for in-place restamps. | DerivedRepair | 63,750 | 1.1 |
| ingested_by | bookkeeping | edge | string | Script that added the edge; absent on every pipeline edge. | ingest_indications; name_drug_nodes | - | - |
| ingest_tag | bookkeeping | edge | string | Batch / undo handle. | drugcentral; oregano_v3; oregano_manual_fix; mondo_equiv; drug_equiv; tissue_equiv | - | - |
| note | bookkeeping | edge | string | Free-text reason on equivalence edges we created. | tissue name match; star-joined to busiest named node | - | - |
| name_source | bookkeeping | node | string | Origins of a Drug node's name if edited | SIDER; DrugCentral; OREGANO | 601 | 0.1 |

### Supplementary Data 1

Supplementary Data 1: Complete catalog of all 27 curated public datasets integrated into MuscleKG (including OREGANO post-build drug/indication integration) plus the internal IdentifierBridge cross-ontology mapping layer (28 rows total), listing each source's biological domain, recorded version in source_version, ingestion window, and official portal or download URL.

| **Source** | **Domain / Scale** | **Official URL** |
| --- | --- | --- |
| Bgee | Gene expression (tissue & cell type) | https://www.bgee.org/download/gene-expression-calls |
| BioGRID | Protein–protein interactions | https://downloads.thebiogrid.org/BioGRID |
| ChEMBL | Bioactive compounds & targets | https://www.ebi.ac.uk/chembl/ |
| ClinVar | Gene–disease & phenotype variants | https://ftp.ncbi.nlm.nih.gov/pub/clinvar/tab_delimited/ |
| CORUM | Mammalian protein complexes | https://mips.helmholtz-munich.de/corum/ |
| CTD | Chemical–gene interactions | https://ctdbase.org/downloads/ |
| DisGeNET | Gene–disease associations | https://www.disgenet.org/ |
| DOID | Disease Ontology hierarchy | https://purl.obolibrary.org/obo/doid.obo |
| DrugCentral | Approved drugs, targets & indications | https://drugcentral.org/download |
| Entrez (NCBI Gene) | Human gene identifiers | https://ftp.ncbi.nlm.nih.gov/gene/DATA/ |
| GO | Gene Ontology (BP, MF, CC) | https://current.geneontology.org/ontology/go-basic.obo |
| GWAS Catalog | Gene–disease & trait associations | https://www.ebi.ac.uk/gwas/docs/file-downloads |
| HPA | Subcellular, tissue & cell-type protein expression | https://www.proteinatlas.org/about/download |
| HPO | Human Phenotype Ontology & annotations | https://hpo.jax.org/data/ontology |
| HPRD | Curated human PTM sites | https://www.hprd.org/ (legacy archive) |
| HuBMAP | Human tissue & dataset sampling | https://portal.hubmapconsortium.org/ |
| IntAct | Molecular interactions (IMEx) | https://ftp.ebi.ac.uk/pub/databases/intact/current/psimitab/ |
| MONDO | Mondo Disease Ontology | https://purl.obolibrary.org/obo/mondo.obo |
| OREGANO | Drug repurposing, indications & labels (post-build) | https://gitlab.u-bordeaux.fr/erias/oregano |
| Phospho.ELM | Phosphorylation PTM sites | http://phospho.elm.eu.org/ |
| PhosphoSitePlus | Curated PTM sites (human) | https://www.phosphosite.org/staticDownloads |
| Reactome | Curated human biological pathways | https://reactome.org/download-data |
| SIDER | Drug side effects & indications | http://sideeffects.embl.de/download/ |
| SIGNOR | Causal signaling & complex formation | https://signor.uniroma2.it/downloads.php |
| STRING | Protein interactions & co-expression | https://string-db.org/cgi/download |
| UniProt | Human proteome, GO & PTM annotations | https://ftp.uniprot.org/pub/databases/uniprot/current_release/ |
| Bouhaddou et al. (2020) | Vero E6 orthologue-mapped PTM sites | https://doi.org/10.1016/j.cell.2020.06.034 |

**Supplementary Data Files**

All benchmark questions, paired language-model outputs, external PubMed edge validation records, and RotatE novel predictions are provided as standalone machine-readable Supplementary Data files for full transparency and reproducibility:

• Supplementary Data 1: Complete 27-dataset catalog (+ IdentifierBridge rules) with recorded source_version, ingestion window, and official portal/download URLs.

• Supplementary Data 2: All 712 Tier 1 clinical multiple-choice questions (150 tuning, 562 test) filtered from MedMCQA, MedQA, MMLU, and MedBullets.

• Supplementary Data 3: All 200 Tier 2 blind natural-language molecular questions (100 muscle-core, 100 non-muscle), answer choices, ground-truth labels, 45-triple retrieval hit flags, and paired No-RAG vs. MuscleKG-RAG predictions across Llama 3.1 8B, Qwen 2.5 14B, and Phi-4 14B.

• Supplementary Data 4: All 200 Tier 3 identifier-grounded muscle-protein questions (including the balanced 50/50 positive–negative abstention control), ground-truth labels, source databases, and all 600 paired No-RAG vs. MuscleKG-RAG runs with provenance citation flags.

• Supplementary Data 5a & 5b: All 160 true MuscleKG edges and 80 type-matched negative-control pairs with NCBI PubMed hit counts, plus the top 8 novel RotatE gene–disease predictions across 6 skeletal muscle disorders (48 candidates) with independent PubMed support alongside 48 degree-matched unlinked control pairs.

• Supplementary Data 6: All 306 external BiomixQA five-choice gene–disease MCQs (Soman et al., 2024 / SPOKE), MuscleKG disease-edge coverage flags (0/2, 1/2, or 2/2 queried diseases), and paired No-RAG vs. MuscleKG-RAG predictions across Llama 3.1 8B, Qwen 2.5 14B, and Phi-4 14B.

• Supplementary Data 7a & 7b: Tier 2 decoding-temperature sensitivity (T = 0.0 [single deterministic run] and T = 0.3, 0.7 [3 replicates each] on Llama 3.1 8B) and full 562-question Tier 1 hypothesis-guided L4 clinical verification summary across all three LLMs.
